# Resolving complex viral infection phenotypes directly from high-content screens

**DOI:** 10.64898/2026.12.02.770760

**Authors:** Janin Schokolowski, Bernhard A. Kramer, Thomas Sabaté, Marvin E. Tanenbaum

## Abstract

Large-scale screens have identified thousands of putative host factors for viral infection. However, identifying relevant regulators of specific stages of infection from long hit lists is challenging, as screens typically use endpoint readouts which provide limited resolution and are confounded by widespread indirect effects. Here, we develop a pipeline that combines live-cell single-vRNP imaging with machine-learning to reconstruct single-cell infection trajectories, enabling functional annotation of host factors in high-throughput. Per cell, the pipeline reports whether and when viral entry, replication and vRNP nuclear export occur, and corrects these values for covariates that substantially impact viral infection. As a proof-of-concept, we screened >150,000 individual cells across 115 host factors, which allowed reassignment of false-positive and false-negative hit calls, placed hits at individual infection stages, and identified host factors that change infection kinetics rather than endpoint success. This screening approach can thus identify relevant host factors and assign their point-of-action in infection directly from the primary screen.

## Introduction

Influenza A virus (IAV) is a major pathogen, causing recurrent seasonal epidemics and occasional pandemics. ^1–3^ The IAV genome comprises eight RNA segments, each encoding one or several proteins. ^4^ The limited protein-coding capacity of IAV makes IAV, like all RNA viruses, dependent on host factors throughout the infection cycle. ^5,6^ IAV engages cellular factors required for viral entry, gene expression, replication and virion assembly, while cellular antiviral proteins limit infection progression and spread. As such, identifying host factors that influence each stage of infection is central to understanding virus–host interactions and can inform the development of host-directed antiviral therapies.

Identification of potential host factors that modulate viral infection can be achieved through different approaches. Host factors that physically interact with viral proteins or RNAs have been identified by mass spectrometry. ^7–10^ A downside of this approach is that interaction with viral components alone does not establish whether a host factor is functionally relevant for viral infection, nor at which stage of infection it might play a role. Complementing interaction-based studies, large-scale perturbation screens – including siRNA, CRISPR-Cas9-mediated knockout and overexpression screens – have played a prominent role in identifying host factors that modulate infection. ^11–13^ Such perturbation screens do provide information on which host factors impact viral infection, but typically provide limited information on the molecular function of the host factor or the stage of infection it is involved in. Most previous host factor screens have used single-variable endpoint readouts of overall infection success, such as the expression level of a viral protein, or a fluorescent or luminescent viral reporter. ^11,12,14^ Such single-variable endpoint readouts do not distinguish between effects of a perturbation on different steps in the viral life cycle (e.g. viral entry or replication), nor whether such host factors impact the viral life cycle directly (e.g. through interaction with viral components) or indirectly, for example by maintaining cellular housekeeping functions like energy production. In the case of IAV, large-scale screens have identified >10,000 mostly unverified candidate host factors that impact infection outcome, representing more than half of all human genes. ^11^ It is possible that many or most of these genes impact infection indirectly, but to experimentally test all genes in these long hit lists to identify key direct regulators of various infection cycle stages would require extensive additional characterization for each host factor, which is beyond what is typically experimentally feasible. Therefore, most potential IAV host factors remain uncharacterized, which has limited the power of large-scale screens in studying host-virus interactions. ^12,15^

Indirect effects – including effects of perturbations on cell growth and viability – are especially problematic in large-scale screens for virus infection, because changes in cell viability, growth rate, morphology and cell-cycle phase can influence viral entry efficiency. ^16,17^ For example, if knockdown of a host factor reduces cell growth, it will reduce cell number upon virus inoculation and thereby increase viral entry efficiency. ^16–18^ Differences in viral entry efficiency can subsequently alter downstream steps in the viral infection cycle too. When higher numbers of viruses enter each host cell, the multiple viral genomes contributing to viral transcription may cause faster and more efficient vRNA replication. ^19–21^ Additionally, in the case of IAV, higher numbers of viral particles entering each host cell enhance genome complementation, further enhancing subsequent steps in the viral life cycle. ^21,22^ A host factor that controls cell growth may therefore be incorrectly labeled as an antiviral factor, as its inhibition increased viral entry and replication, and thereby viral load per cell in the endpoint analysis. Previous endpoint studies have attempted to correct for effects of perturbations on cell density, but such corrections are challenging in endpoint readout assays, as cell density is measured many hours after infection, at which time the infection itself may have altered cell density, for example through inhibition of cell growth or by inducing cell death. An additional limitation of endpoint readouts in large-scale screens is that host factors whose inhibition alters viral infection *dynamics* without (detectably) affecting endpoint viral load will be missed. To overcome the limitations of single-variable endpoint readouts, a method is required that combines the throughput of large-scale screens with the resolution of assays that examine one gene at a time to identify genes involved in specific viral life cycle stages directly from the primary screen.

In this study, we developed an experimental and computational approach for high-content screening that addresses the limitations of single-variable endpoint screens by discriminating direct from indirect effects and by linking perturbations of potential host factors to changes at specific viral infection stages. To read out infection progression with high resolution, we made use of our imaging technology, “vRNP imaging at single-molecule resolution of unmodified negative-strand viruses (VISUN)”, a technology that enables live-cell imaging of infection at single-cell resolution, allowing determination of the moment of nuclear entry, replication and nuclear export of viral genomes in each infected cell. ^19^ We combined this imaging approach with computer vision and extensive covariate correction to identify phenotypes associated with the success-rate or kinetics of individual stages of the infection cycle within the primary screen itself, without requiring separate follow-up experiments. Combining live-cell imaging and single-cell analysis in this way offers three unique and complementary capabilities; first, our approach measures how perturbations to host factors affect completion of individual infection stages, allowing stage-associated phenotypes to be identified within the screen. Second, the high-throughput single-cell analysis accounts for various indirect effects of perturbations, including effects on cell density and morphology, identifying and correcting for genes that impact infection indirectly. Third, live-cell single-cell measurements allow infection timing to be analyzed, which we show can identify phenotypes that endpoint assays may not readily reveal. As a proof-of-concept, we screened 115 potential IAV host factors previously found in end-point host factor screens that had limited functional characterization. Applying our approach to these potential host factors, 1) we identified a fraction of screen hits (36%) that were due to indirect effects of perturbations, 2) we found that many bona fide hits (50% of total) were only revealed after covariate correction, 3) we could assign viral life cycle stages for all hits identified in our screen, and 4) we identified genes whose perturbation altered infection timing without significantly changing the likelihood of completing the infection stage, revealing their role as a host factor. Our approach could support broader studies of potential IAV host factors and, with appropriate adaptation, antiviral drug screens and studies of other viruses as well.

## Results

### Experimental pipeline

To quantify infection progression in individual cells over time, we used VISUN (Fig. 1A,B). ^19^ VISUN employs a nanobody against the viral nucleoprotein (NP) fused to GFP (Nb^NP^) expressed in live cells to visualize single viral ribonucleoprotein complexes (vRNPs), allowing vRNP localization and number to be quantified in live cells (Fig. 1A,B). ^23,24^ VISUN imaging allows estimation of the onset times of vRNP (nuclear) entry, replication and nuclear export in individual cells. ^19^ The ability to resolve individual infection stages makes VISUN a suitable approach for characterizing phenotypes associated with host-factor perturbation. The ability of VISUN to provide live-cell and single-cell measurements additionally allows observation of infection kinetics and single-cell heterogeneity in infection outcome.

**Figure 1:**
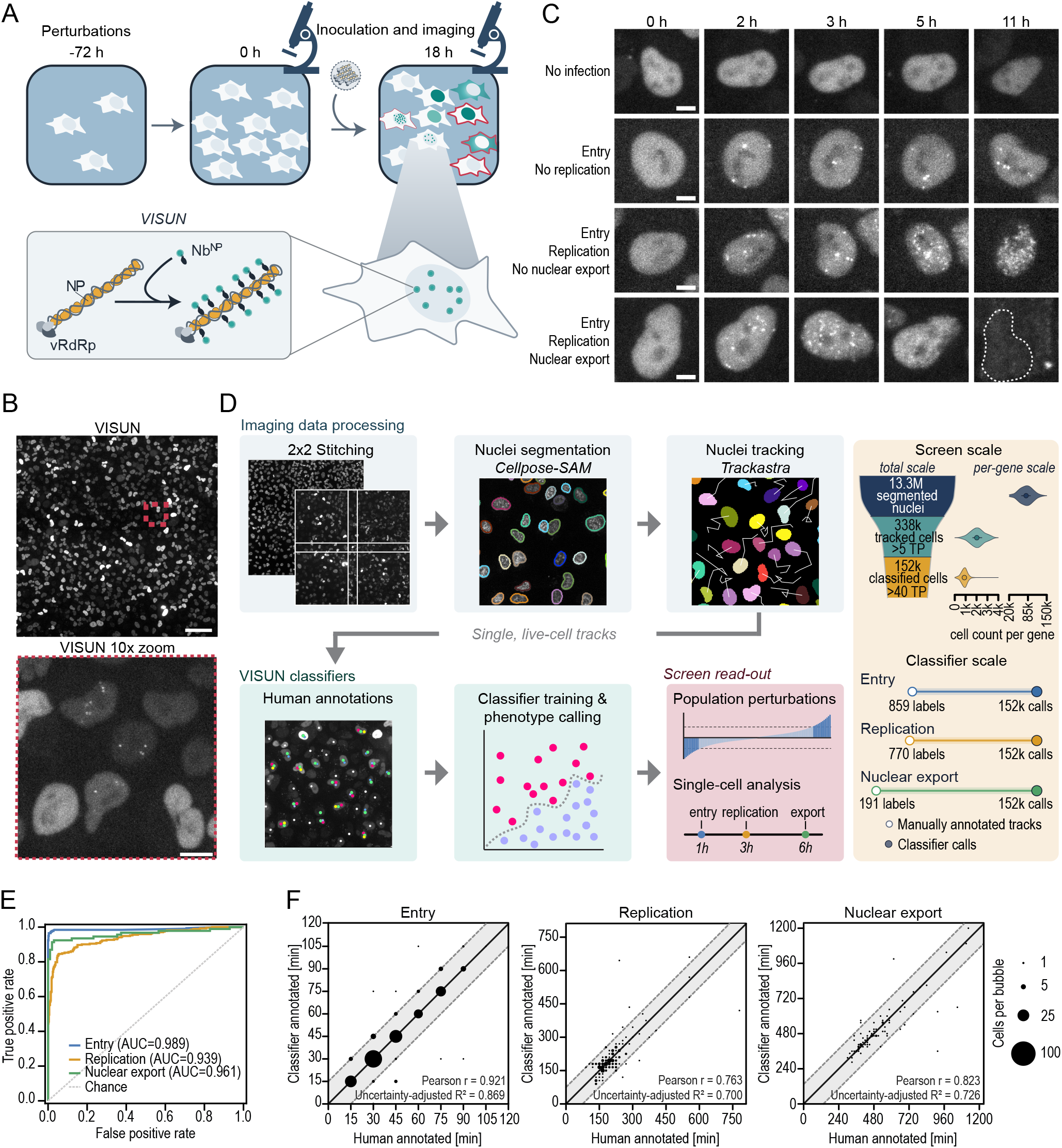
Single-cell classification of perturbation phenotypes for IAV infection using VISUN. (A) Design of the live-cell perturbation screen. A549 cells stably expressing the VISUN reporter system (A549-Nb^NP^-NLS cells) were transfected with siRNAs. After 72 h, the cells were inoculated with influenza A virus (IAV) PR8 at t = 0 h and imaged continuously for 18 h. Inset: principle of VISUN. A fluorescently tagged nanobody that is fused to a nuclear localization signal (Nb^NP^) binds NP on vRNPs, so that individual vRNPs appear as diffraction-limited fluorescent spots. (B) Representative field of view of A549-Nb^NP^-NLS cells acquired at the magnification used throughout the screen (top) and a 10× zoom of the boxed region (bottom; red dashed box in top panel). Scale bars, 100 µm (top) and 20 µm (bottom). (C) Representative single-cell time-lapse series for the four infection outcomes scored in the screen, defined by the furthest detected stage: no infection, viral entry, vRNA replication or vRNP nuclear export. Indicated times are hours post-inoculation. The dashed outline in the last panel marks the nuclear boundary. Scale bar, 5 µm. (D) Image-processing and classification pipeline. Large fields of view were stitched from four images arranged in a 2 × 2 grid with 10% overlap. Nuclei were segmented with Cellpose-SAM and tracked with Trackastra to yield live-cell tracks of individual nuclei. For a subset of tracks, infection phenotypes were annotated manually. These annotations were used to train the VISUN classifiers, which then called viral entry, replication and nuclear export phenotypes for all tracks. The resulting data support two readouts: comparison of phenotype frequencies across perturbations at the population level, and single-cell analysis of the timing of entry, replication and export. Right, screen and classifier scales; density plots show the per-gene distribution of cell counts at each level. (E) Receiver-operating-characteristic curves for the three classifiers evaluated using manual phenotype annotations from cell tracks excluded from training. Areas under the curves (AUCs) are indicated. The dashed grey line indicates chance performance. (F) Agreement between manually annotated and automatically estimated event times for viral entry, replication and nuclear export. Bubble area indicates the number of cells per coordinate (legend, right). The solid diagonal marks perfect agreement, and the grey band indicates the empirical prediction-error range containing at least 90% of cells for each event-time estimator. Pearson r and uncertainty-adjusted R^2^ are shown; the latter accounts for uncertainty in manual annotations estimated from repeated annotations.

Using VISUN, we performed a primary siRNA screen for host factors that modulate IAV infection in A549 cells, a cell line of respiratory origin. siRNA-mediated knockdown was performed in arrayed, multi-well format (Fig. 1A). For the screen, we selected a multiplicity of infection (MOI) of 1 at which both single- and multiple-virion infections occur. In each experiment, cells were inoculated with virus for 90 min, after which the inoculum was removed and the IAV entry inhibitor bafilomycin A1 (BafA) was added to cells to prevent further infection. ^25^ Each screening experiment allowed ∼40 conditions to be analyzed in parallel. In addition to a subset of the 115 siRNAs targeting specific host factors (Fig. S1), each experiment included a panel of controls in duplicate: 1) ‘no siRNA’ control cells (untreated); 2) non-targeting siRNA (siControl) to control for non-specific effects of siRNA transfection; 3) no siRNA control cells, inoculated with three times higher virus concentration (untreated, high MOI (3x)), as a control for increased viral entry; 4) BafA treated cells, as a control for entry inhibition; 5) a siRNA against NP (siNP), as a control for impaired viral ribonucleic acid (vRNA) replication. All siRNAs targeting host factors were assessed in biological duplicates.

In our original description of the VISUN method, the onset times of individual infection stages (e.g. viral entry, initial vRNA replication) were annotated manually based on the number of vRNPs (observable as VISUN foci, see Fig. 1C) over time in each cell. ^19^ To enable large-scale screening, we developed an automated analysis pipeline for infection stage classification based on VISUN images (see Methods). The image analysis pipeline combined nuclear segmentation using Cellpose-SAM with cell tracking using Trackastra and spot detection by Spotiflow (Fig. 1D). ^26–28^ We trained separate classifiers to annotate whether viral entry, vRNA replication and vRNP export occurred in each cell and determine the onset time of each of these infection stages (Fig. 1D, S2A-C, SI table 1-3). We evaluated automated stage classifications and onset-time estimates against human annotations using data withheld from training, which showed that manual and automated analysis agreed closely, confirming the specificity and sensitivity of the automated analysis (Fig. 1E,F, S2D-F and see Methods).

### Cell morphology and density affect screening readouts

A major challenge in high-content screening is that many perturbations impact cell viability or growth, which impacts cell density, and often cell morphology. Since cell density and morphology can, in turn, influence viral entry efficiency, it is critical to consider the impact of perturbations on cell viability and growth when interpreting measurements of viral entry efficiency (Fig. 2A). ^16^ If left uncorrected, the large numbers of genes whose perturbation impacts cell viability or growth could be mis-classified as viral entry regulators. ^17^ Previous studies have developed approaches to correct for such indirect effects of perturbations, including cell density, but since these studies used an endpoint readout, cell density was measured only *after* infection. ^16–18^ Since prolonged infection itself can alter cell density and morphology, these cellular features are ideally determined at the moment of inoculation, the time that they are actually impacting infection and thus the time they are most relevant to measure. Since our approach used live-cell imaging, cellular features could be assessed at the start of infection, allowing optimal measurement and correction for these cellular features.

**Figure 2:**
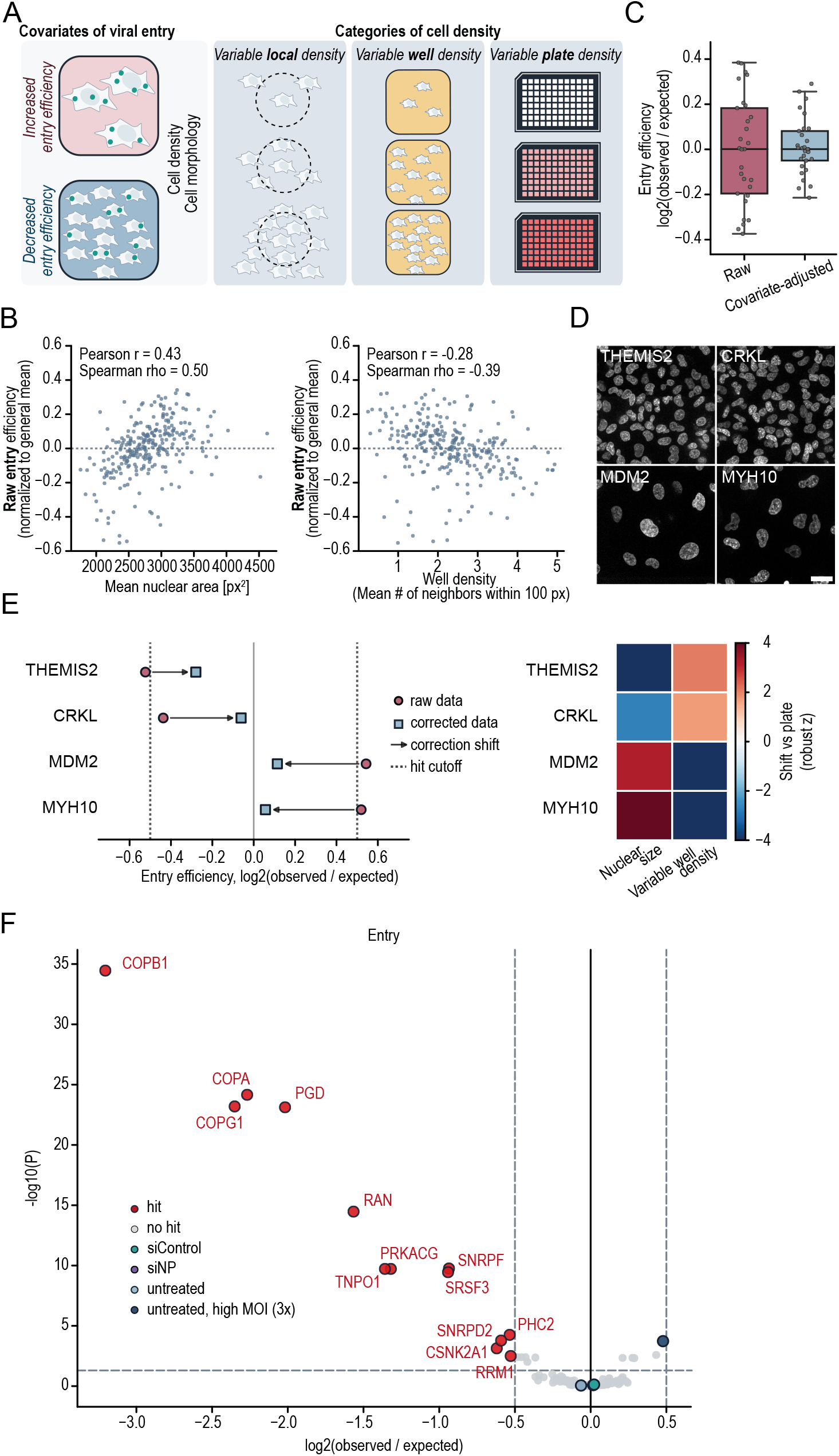
Extensive data normalization enables identification of host factors modulating IAV entry. (A) Schematic of the different covariates of viral entry efficiency that were corrected for. Left: viral entry efficiency varies with properties of the nucleus and its surroundings, increasing in regions with low cell density and with large nuclei (top) and decreasing in regions with high cell density and with small nuclei (bottom). Right: cell density was decomposed into three nested categories, each capturing variation in cell density at a different spatial scale: local density around each cell, well density (mean density across a well) and plate density (mean density across a plate). (B) Raw viral entry efficiency normalized to mean of all wells in the screen, plotted against mean nuclear area (left) and well density, expressed as the mean number of neighbors per cell in each well (right). Each point is one replicate of a condition. The dashed line marks the average level. Pearson r and Spearman ρ are given for each comparison. (C) Viral entry efficiency among reference wells before (raw) and after covariate adjustment, expressed as log2(observed/expected). Raw values use the mean of all siControl and siNP replicates in the screen as the expected value; adjusted values use the probability expected from the correction model. Each point represents one replicate. Boxes show the median and interquartile range; whiskers extend to 1.5 times the interquartile range. (D) Representative nuclear images from selected replicates of THEMIS2 (plate 5), CRKL (plate 1), MDM2 (plate 8) and MYH10 (plate 8), illustrating variation in nuclear size and cell density encountered in the screen. Scale bar, 25 µm for all images. (E) Effect of covariate adjustment on the four wells in (D). Left: viral entry efficiency expressed as log2(observed/expected) before (circles) and after (squares) correction; arrows indicate the correction shift and dotted lines the effect-size threshold for a hit. Right: nuclear size and cell density relative to well average for each replicate, expressed as robust z-scores relative to the references. (F) Covariate-adjusted viral entry efficiency for all perturbations that met the cell-number requirements, shown as log2(observed/expected) against -log10(*P*). Each point represents one perturbation. Hits required an absolute effect of at least 0.50 and a Benjamini-Hochberg-adjusted p < 0.05. Hits and controls are colored and labelled as indicated. Vertical dashed lines mark the effect-size cutoff, and the horizontal dashed line marks the p-value cutoff. P-values were obtained from the hierarchical model described in Methods.

In order to correct for effects of cell density and morphology on viral infection, we measured cellular features describing cell density and morphology for all cells in our screening experiments. Since our experimental setup did not include a whole cell stain, but did contain a DNA stain (Hoechst33342), we used nuclear size and shape as a proxy for morphology. ^29^ Larger nuclei and lower cell density were indeed associated with a higher viral entry efficiency (Spearman’s ρ = 0.50 and -0.39, respectively) (Fig. 2B), confirming that these cellular features are important covariates of infection. We found that cell density varied not only between plates and between wells in a plate, but also within wells, and such local cell density also impacted viral entry efficiency (Fig. S3A-C). Therefore, we decided to correct viral entry efficiency for these cellular features measured at the moment of viral entry. Since correcting for local cell density at the moment of infection requires live-cell imaging, our approach was uniquely suited to perform such correction, in contrast to previous endpoint assays. Correcting for the covariates of viral entry – cell density and morphology – reduced the heterogeneity in viral entry efficiency in controls when comparing different plates, wells and positions within a well, demonstrating the value of this approach (Fig. 2C). Covariate correction also reduced the variation in entry efficiency when comparing different host factor perturbations (Fig. S3D-G). After covariate correction was applied, some perturbations became statistically-significant inhibitors of viral entry, while others were no longer called as hits, suggesting they impacted viral entry indirectly by affecting cell density and/or morphology (Fig. S3H); of 13 genes that showed reduced viral entry in the non-corrected data, 31% (4/13) no longer showed significantly increased or reduced viral entry after normalization for cell density and morphology (SI table 1), and were thus mis-classified as hits in the absence of correction. Two examples illustrate the importance of normalization for the two main covariates of viral entry; first, knockdown of THEMIS2 or CRKL resulted in an increased cell density and decreased nuclear size and therefore a lower viral entry rate as compared to controls (Fig. 2D,E). The degree of viral entry reduction was sufficiently strong that THEMIS2 would qualify as host factor involved in entry. After applying the entry correction, neither gene affected viral entry significantly (Fig. 2E, S3I). Second, knockdown of MDM2 or MYH10 showed the converse: lower cell density and increased nuclear size associated with an elevated viral entry rate that was eliminated after cell density correction, removing the basis for calling either gene an antiviral host factor.

With covariate correction for viral entry in place, several genes were identified as bona fide regulators of viral entry (Fig. 2F, S3J). We defined hits as perturbations that met both the p-value threshold of 0.05 and the absolute log₂ effect-size threshold of 0.5. Among the hits for viral entry, COPI subunits and TNPO1 have been described to varying degrees as supporting viral cell or nuclear entry in previous studies. ^30,31^ SRSF3, RAN and CSNK2A1 have previously been linked to post-entry steps, but not cell entry. ^32–35^ PGD, PHC2, RRM1 and SNRPF have no assigned functions in regulating IAV infection. Taken together, correction for cell density and morphology enabled the identification of novel genes involved in viral entry, while excluding others from involvement in this step of the viral life cycle.

### Dependence of viral replication efficiency on viral entry

A separate challenge of interpreting lists of screening hits lies in assigning the life cycle stage that is affected by a perturbation. The challenge is twofold: first, endpoint readouts of levels of viral proteins or reporter gene expression do not inform on the step in the infection cycle that was affected. We addressed this challenge by using VISUN to measure infection cycle stages directly. A second challenge lies in the fact that any perturbation that suppresses viral entry – directly or indirectly – lowers the number of particles that enter a given cell. Since viral replication speed and efficiency are strongly affected by the number of viruses that enter a cell, impaired viral entry may also lead to a reduction in apparent vRNA replication efficiency. ^19–21^ As such, perturbations that inhibit viral entry may be incorrectly called regulators of vRNA replication.

To quantify the impact of reduced viral entry on vRNA replication efficiency, VISUN cells were inoculated in the presence or absence of the viral entry inhibitor BafA. For these experiments, a low concentration of BafA (7.5 nM) was chosen to reduce viral entry without abolishing it (Fig. 3A). BafA treatment reduced the fraction of cells that showed viral entry, as expected (Fig. 3B), and also reduced the average number of viruses that entered each cell (Fig. 3C). For cells infected by a single viral particle, the number of vRNPs per cell was similar in control and BafA treated cells (Fig. S4A), indicating that BafA reduced the number of viral particles entering each cell, but did not affect the number of vRNPs that entered cells per virus. Among cells that showed viral entry, vRNA replication success fell from 73% in control cells to 43% for BafA treated cells (Fig. 3D), demonstrating that a reduction in viral entry can indeed result in an apparent reduction in vRNA replication efficiency. Importantly, when taking into account the number of viral particles per cell (see Methods), the probability of replication in control and BafA-treated cells was comparable (Fig. 3E), showing that the apparent reduction in replication efficiency is solely due to the reduction in viral entry. Changes in viral entry and replication can therefore become conflated, which can result in mis-assignment of gene function in high-content screens.

**Figure 3:**
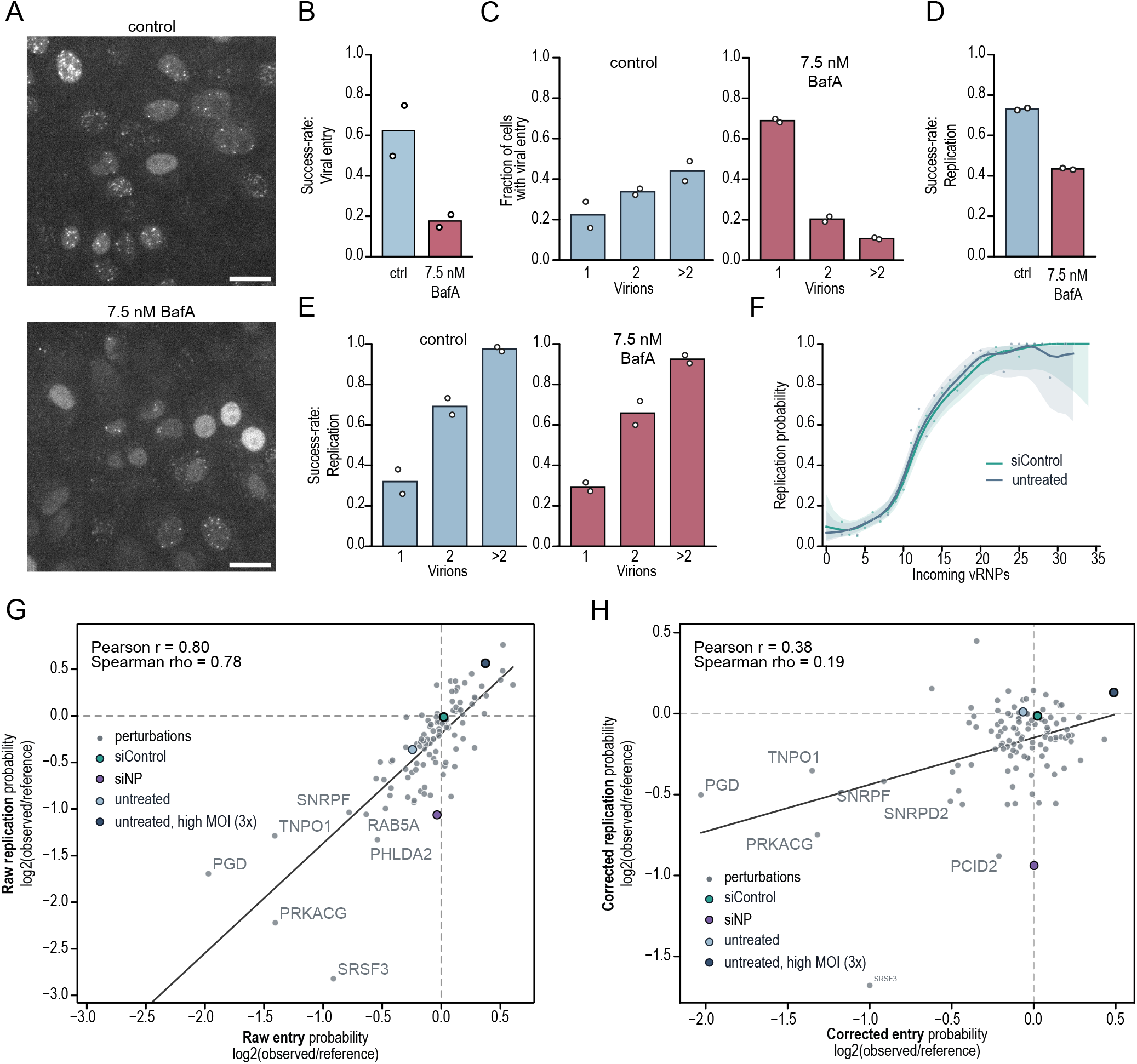
A computational approach to accurately determine vRNA replication efficiency. (A) Representative images of VISUN reporter cells left untreated (control, top) or treated with 7.5 nM BafA (bottom). Images were acquired 1 h post-inoculation. BafA blocks endosomal acidification and vRNP release from the endosome into the cell cytoplasm, and is used here to mimic a perturbation that reduces viral entry. Scale bar, 20 µm. (B) Fraction of cells showing viral entry in untreated control and BafA-treated conditions. Bars show the mean across replicates; points show individual replicate values. (C) Fraction of cells positive for viral entry with one, two or more than two virions in untreated control and 7.5 nM BafA-treated conditions. Bars show the mean across replicates; points show individual replicate values. (D) Fraction of cells positive for viral entry in which vRNA replication was detected in untreated control (left) and 7.5 nM BafA-treated (right) conditions. Bars show the mean across replicates; points show individual replicate values. (E) Fraction of infected cells that showed vRNA replication, stratified by virion number per infected cell, in untreated control (left) and 7.5 nM BafA-treated (right) conditions. Bars show the mean across replicates; points show individual replicate values. (F) Probability of successful vRNA replication as a function of the number of incoming vRNPs detected before replication in untreated (blue line) and siControl (green line) cells. Points show the observed fraction of cells positive for viral entry in which vRNA replication was detected at each vRNP count. Lines show Gaussian-kernel-smoothed binomial fractions; shaded areas show 95% Wilson intervals around the smoothed fractions. Replication probability rises sharply between approximately 5 and 20 incoming vRNPs, representing an increasing probability that a cell was infected by >1 virion. (G, H) Relationship between the effects of each condition on viral entry and vRNA replication before (G) and after (H) covariate correction. Each point represents one condition and shows the mean log2(observed/reference) across replicates. In (G), viral entry is normalized to the reference conditions, and replication is normalized to the siControl for each plate (see Methods). In (H), observed probabilities are compared with those predicted from the respective correction models: the covariate model for viral entry and the siControl- and untreated-trained random-forest model for replication. Only conditions with two replicates, each containing more than 30 cells positive for viral entry, are shown. Grey points represent perturbations; controls are colored as indicated. Solid lines show ordinary least-squares fits. Pearson r and Spearman ρ are reported in each panel. The association in the raw data partly reflects the dependence of replication probability on incoming vRNP load and is reduced after correction.

Since the number of viral particles per cell affects vRNA replication efficiency, identifying bona fide replication hits requires correction for differences in viral entry efficiency among host factor perturbations. To develop a quantitative approach to correct for differences in viral entry, we assessed the relationship between viral entry and replication efficiency in control wells, where we observed different numbers of incoming particles per cell (Fig. S4B). Exact vRNP counting using VISUN is challenging under high-content imaging conditions, as insufficient number of z-slices were acquired to reliably capture all vRNPs in a cell. As such, it was not possible to conclusively call the number of viral particles that infected each cell based on the number of detected VISUN foci (e.g. 8 foci = 1 virus particle, 16 foci = 2 viral particles). Nonetheless, the number of detected VISUN foci likely correlates well with the numbers of virus particles that infected a cell (e.g. a host cell with 8, 11 or 15 detected foci could be infected by either 1, 2 or 3 virus particles, with increasing likelihood of higher number of infecting particles at higher vRNP count). As such, the number of detected VISUN foci should also correlate with replication probability. We therefore plotted the relationship between vRNP count (shortly after viral entry to ensure no replication had yet occurred, see Methods) and probability of successful replication for pooled control samples and observed a strong dependence of replication probability on vRNP number (Fig. 3F). Based on this relationship between incoming vRNP number and replication efficiency, we used random forest regression to account for differences in viral entry when determining replication probability (Fig. S4C-F). Before correction, a strong correlation between viral entry efficiency and replication probability was observed (Fig. 3G, Spearman’s ρ = 0.78), indicating that perturbations affecting viral entry would be incorrectly called as regulators of replication. After correction, however, the association between viral entry and replication defects was largely lost (Fig. 3H, Spearman’s ρ = 0.19). A few genes remained hits for both viral entry and replication after adjusting for viral entry, which may represent bona fide regulators of both entry and replication.

In summary, effects of host factor perturbation on viral entry and downstream vRNA replication are conflated in raw data. Viral entry efficiency varies due to genuine involvement of the depleted gene or indirect reasons such as cell density. However, both need to be removed before assessing replication effects to identify host factors involved in replication, which can be achieved by using the relationship between incoming vRNP number and replication probability described here.

### Linking host factors to specific stages of the IAV infection cycle

After correction for the number of incoming vRNPs per cell, eight perturbations were classified as inhibitors of vRNA replication (Fig. 4A). The siNP condition, which was included as a positive control for replication, was scored as one of the replication inhibitors, providing validation for our analysis pipeline. Among the genes newly identified as regulating replication, PCID2 and SRSF3 have the clearest precedent; PCID2 is a subunit of the TREX-2 complex, and is required for nuclear export of viral mRNAs, so PCID2 depletion likely limits viral protein synthesis and, in turn, genome replication. ^36^ SRSF3 has previously been shown to promote both nuclear and cytoplasmic transport of viral mRNAs, and may therefore also be needed for viral protein synthesis. ^32^ LGALS3BP was the only perturbation that increased vRNA replication efficiency. LGALS3BP is an interferon-stimulated gene (ISG) that was characterized to restrict IAV spread *in vivo*, which aligns with our findings linking it to inhibition of vRNA replication. ^37^ None of the other hits have been previously implicated in a specific infection cycle stage. However, UBR5 and BAG2 have been recovered as interaction partners of the viral polymerase, while SNRPD2 was identified as an NP interaction partner, suggesting that they may act as direct regulators of vRNA replication. ^7,38^ ADGRG1 and RRM1 – the latter was also a hit in the entry analysis – in contrast, had no known function or relevant interaction partner in the IAV cycle. In summary, our screening approach was able to assign functions of multiple host factors to the replication stage of viral infection.

**Figure 4:**
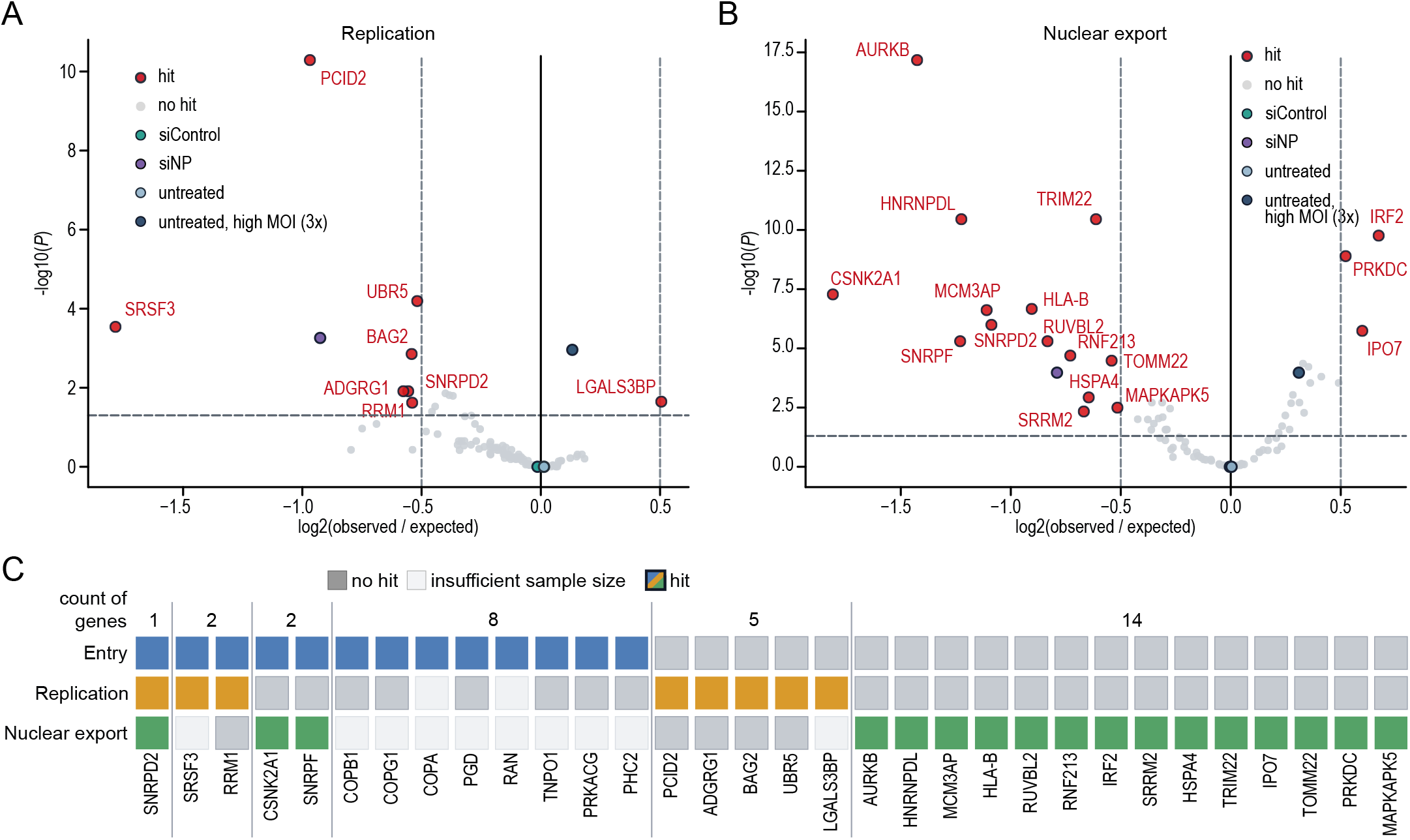
Comparative profiling resolves host factor dependencies across IAV entry, replication, and nuclear export. (A) vRNA replication efficiency after covariate adjustment for all perturbations that met the cell-number requirements, shown as log2(observed/expected) against -log10(*P*). Each point represents one perturbation. Hits required an absolute effect of at least 0.50 and a Benjamini-Hochberg-adjusted p < 0.05. Hits and controls are colored and labelled as indicated. Vertical dashed lines mark the effect-size cutoff, and the horizontal dashed line marks the p-value cutoff. P-values were obtained from the hierarchical model described in Methods. (B) As in (A), for vRNP nuclear export efficiency after covariate adjustment. Export was assessed among cells in which viral entry and vRNA replication had been detected. (C) Summary of genes called as hits in at least one infection stage. Each column represents one gene and each row viral entry, vRNA replication or vRNP nuclear export. Colored boxes indicate hits. Dark grey indicates that the formal test was applied but the hit criteria were not met. Light grey indicates that the formal test could not be applied because too few cells were available, irrespective of the point estimate. Controls were excluded. Genes are grouped by the combination of infection stages affected; numbers above the matrix give the number of genes in each group.

Nuclear export of vRNPs is the next stage in the viral life cycle that is detected by VISUN and automatically classified in our pipeline. Calling hits for vRNP nuclear export also recovered both genes with known functions in nuclear export and genes with no assigned function in IAV infection (Fig. 4B). In total, 17 genes were identified as modulators of vRNP nuclear export. As for vRNA replication, we searched for covariates such as cell density or nuclear size that impact vRNP export and could result in errors in export calling. However, we found only weak associations between features that were measured and nuclear export efficiency, which were nonetheless corrected for (Fig. S5A,B). Of the nuclear export hits, the association of CSNK2A1, the catalytic subunit of CK2, with nuclear export was unexpected, because CK2 was previously reported to enhance polymerase activity and has been linked to both viral transcription and vRNA replication, but not to nuclear export. ^34,35^ One possible explanation is that CSNK2A1 could be primarily involved in later stages of replication. If so, CSNK2A1 depletion would not result in a delay in replication onset, but would result in insufficient accumulation of the viral RNAs and thus in the proteins that trigger vRNA nuclear export. SNRPD2 scored as a hit in the viral entry, replication and nuclear export analyses (Fig. 4C). It is possible that the defect in nuclear export is a consequence of insufficient replication for SNRPD2 too. Alternatively, SNRPD2 may regulate nuclear export directly, as SNRPD2, like several other nuclear export hits (SNRPF, HNRNPDL and SRRM2) is involved in mRNA splicing and mRNAs of both M and NS segments – which encode viral proteins that promote vRNP export – undergo splicing. ^39^ AURKB appeared in earlier screens as a candidate host factor without being assigned to a specific infection stage. ^7,12^ Finally, knockdown of IRF2, PRKDC or of IPO7 increased the probability of vRNP nuclear export success, demonstrating that they are restrictive rather than supportive for nuclear export.

In summary, across the three infection stages observed by VISUN, 32 of 115 potential host factors scored as hits in at least one stage (Fig. 4C). Our screening approach could thus successfully assign host factors to specific infection cycle stages and discriminate host factors that regulate various IAV infection stages directly from those that alter infection stages mainly through changing general cellular features or earlier infection stages.

### Single-cell analysis of infection kinetics identifies additional perturbation phenotypes

Live-cell imaging of viral infection not only provides information about whether individual infection stages are completed, but also about the timing of completion of each stage. Differences in the duration or onset time of different stages of the viral life cycle may occur even for infections that ultimately reach successful vRNP nuclear export. Such differences in timing reflect bona fide phenotypes that report on host factor function, but may not be readily captured in endpoint screens. Measuring infection kinetics may therefore allow a more fine-grained phenotype classification of perturbations and also allow identification of additional host factors involved in IAV infection. Among host factor perturbations showing altered infection timing, those with more rapid infection are especially interesting, as these host factors may represent important viral restriction factors. We therefore examined differences in infection timing among cells that completed the three infection stages measured in our screen.

For each cell that successfully completed viral entry, vRNA replication and vRNP nuclear export, we measured three intervals: 1) entry timing, defined as the time from inoculation to the first appearance of vRNPs in the cell nucleus; 2) replication timing, defined as the time from viral entry to the moment that replication was first observed; 3) vRNP nuclear export timing, defined as the interval from replication onset to the onset of vRNP nuclear export (Fig. 5A). We used k-means clustering to group cells by the three timing measurements, without reference to which perturbation each cell came from. This clustering approach resolved six classes of infection kinetics across the entire dataset (Fig. 5A-C, S6A). Each of the six classes showed a distinct combination of the three intervals. Class 1-3 showed fast infection progression, each with rapid kinetics at a different stage in the infection cycle, while class 4 behaved similar to siControl average and classes 5 and 6 showed delays in the different infection stages. Specifically, cells in class 1 show fast viral entry and fast nuclear export. In class 2 cells, viruses replicate rapidly, while in class 3 cells enter late (60 min) but have faster replication and nuclear export kinetics. Class 4 cells show early entry, with replication and export intervals close to the control. Class 5 cells show late vRNA replication and class 6 cells show late vRNP export.

**Figure 5:**
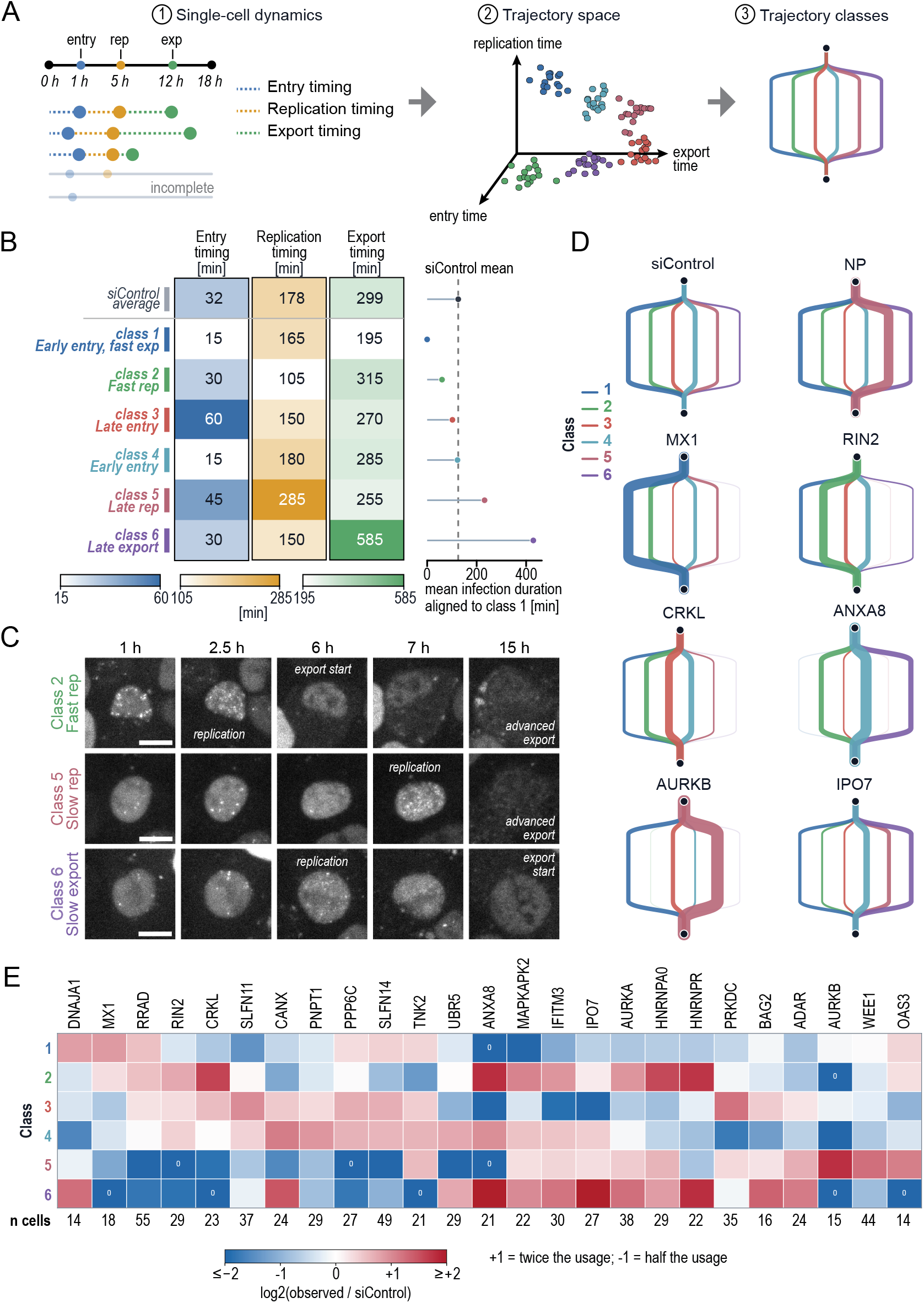
Temporal profiling of single cells identifies non-essential host factor functions. (A) Strategy for defining single-cell infection trajectories. (1) For each trajectory, the times of viral entry, replication onset and nuclear export onset were extracted from the live-cell imaging data. Trajectories that did not complete all three events within the 18 h imaging period were classified as incomplete and excluded from this analysis. Three timing intervals were calculated: 1) entry timing; the time from inoculation to viral entry, 2) replication timing; the time from entry to replication onset, and 3) export timing; the time from replication onset to nuclear export onset. (2) Each complete trajectory was represented in a three-dimensional space defined by these three intervals. Trajectories required a nuclear-export classifier probability of at least 0.75 for inclusion. (3) k-means clustering of the trajectories produced six classes. In the class diagram, trajectories progress from the top node to the bottom node through the three infection stages analyzed in our data; ribbon width is proportional to the fraction of cells assigned to each class. (B) Timing characteristics of the six classes. Left: numbers show the median entry, replication and export intervals for each class in minutes; the siControl population average is shown above for reference. Color scales are independent for each timing interval and span the minimum to maximum displayed value. Right: mean completion time from inoculation to nuclear export, plotted as minutes slower than class 1, the fastest class. The dashed line marks the siControl mean. Classes are numbered by increasing mean completion time and named for the timing feature that most distinguishes them from the siControl reference. (C) Representative images from a time-lapse series from classes 2, 5 and 6, illustrating fast replication, slow replication and slow nuclear export, respectively. Text indicates the onset of replication and nuclear export; “advanced export” marks a later frame after export onset. Times are hours post-inoculation. Scale bars, 10 µm. (D) Distribution of the six trajectory classes in siControl and selected perturbations. Each line represents one class, and line width is proportional to the fraction of complete trajectories assigned to that class. Colors and class numbers correspond to (B). (E) Class usage for the 25 gene perturbations with the strongest class change compared to siControl. Rows represent the six classes and columns the perturbations. Color shows log2(observed/expected class usage), where the expected usage was obtained from plate-matched siControl cells; +1 indicates twice and -1 half the expected usage. The color scale is limited to -2 to +2, and a white 0 marks a class in which no cells were observed. Genes are arranged by similarity of their changes in class usage. The numbers of included cells are shown below each gene.

Cells of all six classes of infection kinetics were found among untreated cells, siControl and most perturbations, but the proportion of cells assigned to each class varied across perturbations (Fig. 5D, S6B,C). As a positive control, siNP increased the fraction of cells in classes with slower vRNA replication even for infected cells that did complete all three infection stages. Interestingly, depletion of MX1, RRAD or RIN2 shifted cells towards classes 1 and 2 with faster nuclear export and replication, respectively, and almost completely eliminated the slowest infection class 6 (Fig. 5E). All three genes are interferon-induced genes and RIN2 and RRAD have been annotated in previous IAV host factor screens as antiviral genes. ^11,40^ MX1 is well characterized for its anti-IAV activity. ^41^ These results suggest that even at baseline expression in the absence of interferon all three ISGs impact infection kinetics. Many other perturbations that did not meet the criteria to be classified as a hit in any of the other analyses affected infection kinetics (Fig. 5D,E), including ADAR which delayed infection progression with increased proportions of class 5 and 6 cells, and ANXA8 that showed fast replication and delayed nuclear export, with increased proportions of cells in class 2 and 6 and fewer cells in class 1, 3 and 5. In all, several host factors, including MX1, RIN2 and ADAR, were identified that showed significant differences in infection kinetics compared to controls (P < 0.05), but were not significant in the static analysis of infection stage success (see Fig. 4C and SI table 1). Since several host factor perturbations affected infection timing in similar ways (i.e. showed similar distributions of specific infection classes), we asked whether these genes shared known functions or pathway associations. However, we did not observe clear patterns in related functions (Fig. S6D), suggesting that different molecular functions of host factors can result in similar changes in infection dynamics upon host factor depletion. In summary, kinetic analysis allowed a higher resolution phenotypic description of perturbations, and enabled identification of additional regulators of IAV infection.

## Discussion

In this study, we combined live-cell imaging of single IAV vRNPs with automated single-cell analysis to screen candidate host factors for IAV infection. ^19^ The screen provides three types of information that a single-variable endpoint readout does not. First, each perturbation phenotype is assigned to a specific stage of the infection cycle, so the infection stage at which a host factor acts follows from the primary screen rather than from labor-intensive follow-up experiments. Second, the features of each cell at the moment of inoculation (e.g. cell morphology), as well as the number of vRNPs that entered each cell, are measured for all cells in which infection is scored. Using this information, the contribution of covariates to a phenotype can be removed, which aids in identification of indirect effects and further improves accuracy in assigning host factors to specific infection cycle stages. Third, the timing of each sub-step is measured, which provides a second class of phenotype: perturbations that change how fast infection proceeds rather than whether infection succeeds. Together, these three advances allow rapid identification of host factors involved in a specific infection stage of interest and may thus aid in understanding how host factors shape viral infection.

Cell density and cell morphology have been linked to the efficiency of viral entry, and computational corrections for such population context have been developed for endpoint screens. ^16–18^ Live-cell imaging adds several elements to such corrections. First, cell density and cell morphology are measured at the moment of inoculation, the moment at which both features act on viral entry, rather than after a prolonged infection that itself changes both features. Second, viral entry is measured directly in each individual cell, so the number of vRNPs that entered a cell can be used to predict the probability of vRNA replication in that cell, which separates effects on vRNA replication from indirect consequences of altered viral entry. The two corrections changed hit calling substantially: 25 of 115 genes changed between hit and non-hit calls for at least one infection stage, with 9 perturbations losing a phenotype and 16 perturbations gaining a phenotype that the uncorrected data had masked. Together, the two corrections remove a major class of false-positive hits and recover genuine hits. It is important to note that some other forms of non-specific effects typical for large-scale screens still persist in our approach; siRNAs can have off-target effects, so perturbation phenotypes need to be validated using multiple siRNAs or orthogonal approaches. Additionally, some perturbations may inhibit viral infection by perturbing general cellular homeostasis (e.g. nucleotide metabolism), rather than through direct interaction with viral components. While such effects can be considered indirect, they nonetheless represent true hits, and they inform on mechanisms of viral infection.

Beyond the efficiency of completion, the live-cell imaging also reports the timing of each sub-step of infection. Clustering of single-cell timing measurements resolved six classes of infection kinetics, which were present among control cells and among most perturbations. It is important to note that the specific number of classes (six) identified here does not represent a universal feature of IAV infection, but rather an optimum for unbiased clustering of our data. A different cell number included in the analysis could result in a different number of classes. Therefore, the clustering approach into these classes should be considered as a research tool to compare infection dynamics among perturbations, rather than as a universal descriptor of infection itself. Multiple perturbations changed the proportion of cells in each class; depletion of MX1, RIN2 and RRAD, three interferon-stimulated genes with antiviral activity, shifted cells toward the fastest classes, which suggests that all three genes slow the progression of infection, even at basal expression levels present in cells without exogenous interferon. ^40,41^ Several other perturbations changed the distribution of cells over the six classes without reaching the hit criteria for success of a sub-step, so a screen that scores completion of a sub-step would classify such genes as not involved in infection. Host factors therefore do not fall into the two categories of ‘essential’ and ‘not involved’; a host factor can also modulate the rate at which infection proceeds, which we showed as proof of concept. How a change in infection kinetics impacts the number of progeny virions produced per cell remains an important topic for future work.

Assignment of a perturbation to a specific infection stage depends on which molecular events the imaging readout reports. In this study we employed VISUN, which reports on three important sub-steps in the IAV infection cycle: viral entry, replication and nuclear export. While these events represent important processes in viral infection, other key steps in the infection cycle are not visualized, including viral transcription and virion budding. Addition of other fluorescence sensors, either existing or newly-developed, could complement VISUN to provide an even more fine-grained view of host factor perturbation phenotypes. It is also important to note that VISUN imaging measures nuclear entry, not cell entry, so our viral entry hits represent either cell entry or nuclear translocation defects. Discriminating nuclear from cell entry defects can be achieved using a VISUN cell line with cytoplasmic expression of the Nb^NP^. Additionally, calling vRNA replication in our assay is based on the first increase in vRNP number, so the replication call reports the *onset* of vRNA replication rather than the *extent* of vRNA replication. A perturbation that slows vRNA replication only after replication has initiated would therefore leave the replication call unaffected, while the late replication block could reduce the accumulation of the viral proteins that drive vRNP nuclear export and could appear as a defect in vRNP nuclear export. CSNK2A1 is the clearest candidate for such an assignment; depletion of CSNK2A1 did not affect the onset of vRNA replication but reduced vRNP nuclear export, even though CSNK2A1 has previously been implicated in viral transcription and vRNA replication rather than in nuclear export. ^34,35^ Measurement of vRNP accumulation throughout the infection cycle, rather than of the onset of replication, would further discriminate functions in replication versus nuclear export. One possibility is to combine VISUN with an RFP reporter virus, allowing both early and late measurements of viral progression, similar to approaches we performed previously for picornaviruses. ^42^ Additionally, endpoint measurements of total vRNA or viral protein levels – which could be added to the current live-cell approach – could discriminate late replication defects from nuclear export phenotypes directly in a primary screen.

The experimental and computational pipeline developed here has several applications beyond the screen performed in this study. The approach can be applied directly to other IAV strains and to other types of perturbation (e.g. other siRNA libraries, CRISPR/Cas9 guide libraries). Small-molecule libraries of potential modulators of infection can be screened in the same assay, which would assign the sub-step at which a candidate antiviral compound acts. Furthermore, perturbations can be combined with various treatments to alter cell state (e.g. interferon treatment) to examine how such treatments affect host factors. Combining the vRNP readout with live-cell reporters of cell-cycle state or of interferon signaling would further relate the progression of infection to the state of the infected cell. Beyond IAV, the approach presented here could be applied to other viruses for which a high resolution live-cell readout is available, which already exists for HIV, RSV, CVB3 and EMCV, but can be generated relatively easily for other viruses as well. ^42–45^

The main limitation of our approach is the limited throughput compared to endpoint readout screens. Optimal tracking of single cells over time and scoring the three sub-steps of the infection cycle visualized by VISUN requires that the same positions are imaged every 15 to 20 min for 18 h, which limited each experiment to approximately 40 conditions in our microscope setup. As such, the approach is well suited to test dozens to hundreds of the genes, for example the entire vRNP interactome, or all high-confidence hits from earlier screens, but the throughput is currently insufficient for genome-wide screens. To further improve the throughput, several adjustments to the assay are possible. First, lower temporal resolution (images acquired every ∼60 min) could be combined with cells that are less motile to facilitate cell tracking at longer imaging intervals. Alternatively, use of a lower magnification objective (20x or 40x) would increase the number of cells analyzed per field-of-view and thus improve the throughput, but may require improvements in VISUN foci brightness, for example by fusing the Nb^NP^ with multiple fluorophores. Finally, instead of arrayed libraries, pooled screens combined with *in situ* sequencing, could also increase the number of genes that can be screened in a single experiment. ^46,47^

In summary, our study has developed an experimental and computational approach for high throughput assignment of host factors to specific viral infection stages that will hopefully aid dissecting the complex interaction between viruses and their hosts.

## Resource Availability

### Lead contact

Further information and requests for resources and reagents should be directed to and will be fulfilled by the Lead Contact, Marvin Tanenbaum.

### Materials availability

The plasmid used in this study has been deposited at Addgene (#242815 pHR-NbNP-AausFP1-GB1-NLS). Other unique reagents generated in this study are available from the Lead Contact with a completed Materials Transfer Agreement.

### Raw data and code availability

All code and raw data relevant to this manuscript will be made publicly available upon publication of the manuscript.

### LLM disclosure

During the preparation of this work, the authors used ChatGPT (OpenAI) and Claude (Anthropic) to assist with language editing and code annotation and generation. Following their use, the authors thoroughly reviewed and revised all generated outputs and assume full responsibility for the content of the published article. The scientific concepts, analyses, interpretations, and conclusions were entirely devised, implemented, and verified by the authors.

## Acknowledgments

We acknowledge all members of the Tanenbaum lab for helpful discussions. J.S., B.A.K. and M.E.T. are supported by a grant from the European Union (ERC, VirIm, 101044794). B.A.K. was supported by an EMBO Postdoctoral Fellowship (ALTF 742-2023). T.S. was supported by the Human Frontier Science Program (HFSP) Fellowship LT0031/2026-L (DOI: 10.52044/HFSP.LT00312026-L.pc.gr.244666). M.E.T. was financially supported by the Oncode Institute, which is funded in part by the Dutch Cancer Society (KWF).

## Author contributions

Conceptualization, J.S. and M.E.T.; Data curation, J.S. and B.A.K.; Formal analysis, J.S., B.A.K. and M.E.T.; Funding acquisition, M.E.T.; Investigation, J.S. and B.A.K.; Methodology, J.S., B.A.K. and M.E.T.; Project administration, J.S., B.A.K. and M.E.T.; Resources, J.S., B.A.K. and M.E.T.; Software, B.A.K.; Supervision, M.E.T.; Validation, T.S.; Visualization, J.S., B.A.K. and M.E.T.; Writing, J.S., B.A.K. and M.E.T.

## Material and Methods

### Experimental details

#### Cell lines

A549-NbNP-NLS cells based on A549 cells (ATCC, Cat# CCL-185, isolated from the lung cancer of a 58-year-old white male) were engineered to stably expressing a nanobody that binds IAV NP fused to the bright green fluorescent protein AausFP1 and an nuclear localization signal (NbNP-AausFP1-NLS). A549, MDCKII and HEK293T cell lines were cultured in DMEM (4.5 g/L glucose, GIBCO, Cat# 31966021) in presence of 10% fetal bovine serum (FBS, Sigma-Aldrich, Cat# F7524) and 1% penicillin/streptomycin (GIBCO, Cat# 15140122) and passaged with TryplE (GIBCO, Cat# 12605010) when 80-95% confluent. Cells were grown under 5% CO2 at 37°C. Cell lines were regularly tested for mycoplasma infection.

#### IAV production

Influenza A/Puerto Rico/8/1934 (PR8) virus was rescued using an eight-plasmid reverse-genetics system. Plasmids carrying each of the eight viral genome segments under bidirectional promoter control were introduced into a co-culture of HEK293T and MDCKII cells using FuGene transfection reagent (Promega, Cat# E2311), following the manufacturer’s instructions. At 16 h post-transfection, the culture medium was exchanged for OptiMEM (Thermo Fisher Scientific, Cat# 11058021) containing 1 μg/mL TPCK-treated trypsin (Merck, Cat# 20233). After a further 48 h, virus-containing supernatant from the HEK293T/MDCKII co-culture was collected and transferred onto MDCKII cells for a 2 h inoculation period. The cells were subsequently washed and maintained in trypsin-supplemented OptiMEM. Supernatants were harvested 2–3 days later, following the appearance of cytopathic effects, and stored at −80 °C.

### Method details

#### Cell culture for imaging

Cells were seeded in 384-well glass-bottom plates (μ-Plate, Ibidi, Cat# 89627) and cultured to 70–90% confluence before imaging. During live-cell imaging, cells were maintained in L-15 medium supplemented with 10% FBS and 1% penicillin/streptomycin. Live-cell experiments were conducted at 37 °C under atmospheric CO₂ conditions.

#### Drug treatments of cells

For live-cell imaging, nuclei were visualized by staining DNA with Hoechst 33342 (Thermo Fisher Scientific, Cat# 62249) at a final concentration of 1 μg/mL. Influenza A virus (IAV) entry was inhibited using the vacuolar-type H⁺-ATPase inhibitor bafilomycin A1 (BafA; Merck, Cat# SML1661-.1ML). BafA was added to a final concentration of 50 nM or added at 7.5 nM concentration together with the virus inoculate to ensure entry reduction instead of complete blockage (Fig 3A-E).

#### siRNA library design

For inclusion of genes in the siRNA library, we focused on host factors that were identified as hits in multiple previous IAV perturbation screens, but that remain unvalidated or poorly characterized. Candidate pro-viral host factors were included if they appeared in at least five previous perturbation screens, while candidate antiviral proteins were included if they appeared in at least two previous screens. Priority was given to genes also detected by viral interactome analysis. Several genes were further included with well-characterized roles in the IAV infection cycle as controls. Only host facts were included that are expressed in A549 cells. See Fig. S1.

#### siRNA transfection

For siRNA transfection experiments, a custom, predesigned ON-TARGETplus library was obtained from Horizon Discovery. Each target gene was represented by a pool of four siRNAs supplied at 0.1 nmol per well. A non-targeting siRNA pool was included as a negative control (siControl), whereas an siRNA pool targeting KIF11 was used as a positive transfection control (siKIF11). Transfection efficiency was assessed based on the characteristic mitotic-arrest phenotype of cells transfected with siKIF11. In addition, two siRNAs targeting the IAV nucleoprotein gene (siNP) were obtained: 5′-GAACAAUGGUGAUGGAAUUUU-3′ and 5′-GGAUCUUAUUUCUUCGGAGUU-3′. One sequence had been previously published [1], whereas the second was designed using the Horizon Custom siRNA Design Tool.

Gene knockdown was achieved by two consecutive transfections with siRNA pools targeting the same gene. A549-Nb^NP^-AausFP1-NLS cells were seeded into 384-well plates and reverse-transfected using Lipofectamine RNAiMAX Transfection Reagent (Invitrogen, Cat# 13-778-075) according to the manufacturer’s instructions, with a final siRNA concentration of 5 nM per well. After 24 h, transfection performance was evaluated by monitoring the mitotic-arrest phenotype induced by KIF11 depletion, and the cells were transfected a second time with the same siRNA pools. Following an additional 24 h, the medium was replaced, and the cells were incubated until 72 h after the first round of siRNA transfection. Subsequently, live-cell imaging was performed on siRNA transfected cells. See Fig. 1A.

#### Screening experiment design

All screening data represents data from two independent biological repeats, imaged on different days. All controls (untreated, untreated high MOI (3x), siControl, siNP, BafA and siKIF11) were present as technical duplicate on each plate. In total, eight plates were imaged including a total of 16 control wells. Four fields of view (FOV) per well were imaged for each well, as described below in ‘Microscopy acquisition settings’. Imaging started at the moment of addition of the virus inoculate. All samples were treated with BafA after 90 min of inoculation. The specific BafA controls contained BafA already in the inoculate to serve as controls for viral entry blockage. See Fig. 1A.

### Microscopy

#### Hardware

Fluorescence imaging was carried out on a Nikon Ti2 inverted microscope operated with NIS-Elements software (Nikon). The system was equipped with an X-Light V3 spinning-disk unit with a large field of view (CrestOptics), a Kinetix camera (Teledyne Photometrics), and a motorized piezoelectric stage. Images were acquired using a 60×/1.40 NA oil-immersion objective. Axial drift was corrected with the Nikon Perfect Focus System. The microscope stage was enclosed in a temperature-controlled chamber, allowing live-cell imaging at 37 °C.

#### Microscopy acquisition settings

For all imaging experiments, exposure times were set to 50 ms for the 405 nm channel and to 100 ms in the 488 nm channel. Long-term live-cell imaging was performed at 15 min intervals. At each acquisition, four fields of view, with 10% overlap were acquired and computationally combined after imaging. For every x–y position, three z-planes were collected at 1 μm distance. VISUN fluorescence was detected in the 488 nm channel and Hoechst 33342 in the 405 nm channel. See Fig. 1A, B and D.

For measurements of vRNP count per infected cell (see Fig. 3), images were acquired continuously without a delay between consecutive frames using a single z-plane. Individual x–y positions were recorded for 20 s to quantify the number of vRNP puncta per cell.

### Quantification and statistical analysis

Unless otherwise stated, computational image analysis and statistical analysis were performed using Python 3.11.

#### Maximum intensity projection of z-slices

Three focal planes were combined into one image per channel and acquisition by maximum-intensity projection using Nikon NIS-Elements AR (5.21.03).

#### Image preprocessing and stitching

Each FOV was corrected for camera dark signal and uneven illumination. Channel-specific flatfields were generated by averaging several thousand reference images of cells stained with NHS-ester dyes in all four acquisition channels, acquired before the experiments using the same settings. After darkfield subtraction, each image was divided by the corresponding flatfield normalized to its mean. See Fig. 1D.

The four overlapping FOVs of each well were stitched using an adapted m2stitch implementation [2]. Microscope stage coordinates provided initial positions, which were refined by cross-correlating the Hoechst signal in neighboring overlaps to determine the shifts that best aligned the nuclei. The same shifts were applied to the VISUN channel, and stitched images were cropped to common dimensions within each time series. See Fig. 1D.

#### Nuclear segmentation and tracking

Nuclei were segmented in the Hoechst channel using a custom Cellpose-SAM model [3], trained to accommodate variation in nuclear size and shape between siRNA perturbations. Nuclei were tracked with Trackastra [4] using the pretrained general_2d model. Integer linear programming selected links jointly across the complete time-lapse rather than independently between consecutive acquisitions. The resulting tracked nuclear masks defined the regions used for VISUN spot detection and fluorescence measurements. See Fig. 1D.

#### Spot detection and assignment to nuclei

VISUN spots were detected in the VISUN channel using the built-in general Spotiflow model [5]. A spot was kept when the model assigned it a detection probability of at least 0.1. A spot was assigned to a nucleus when its center fell within that nucleus’ tracked mask. Spots outside all masks were not counted. The number of assigned spots was recorded for each tracked nucleus at each acquisition. See Fig. 1D.

#### Fluorescence intensity and texture quantification

Fluorescence intensity and texture were measured within the tracked nuclear masks and used as classifier inputs. VISUN texture captured the transition from individually resolvable spots to a diffuse nuclear signal during replication.

Intensity and texture were measured in both the Hoechst and VISUN channels. Background was estimated manually from cell-free regions for each channel and subtracted; negative values were set to zero. Mean and integrated nuclear intensity were recorded.

The spatial distribution of fluorescence was summarized with Haralick texture features [6]. For each nucleus, the image was cropped to its bounding box, pixels outside the nuclear mask were set to zero, and pixel values were represented with 256 gray levels. A normalized, symmetric gray-level co-occurrence matrix was calculated at a single distance of 7 pixels in four directions (0, 45, 90 and 135 degrees). Contrast, dissimilarity, homogeneity, energy, correlation and angular second moment were calculated and averaged across directions to reduce sensitivity to nuclear orientation.

Spot counts and fluorescence measurements were joined by plate and well, acquisition time and track identity, producing one row per nucleus per acquisition.

Definitions, calculations, units and analysis-specific aggregation of the image-derived and cell-context measurements are provided in Supplementary Table 3.

#### Phenotype classification and event timing

Each tracked cell was assigned yes/no calls for viral entry (detected as nuclear vRNP entry), replication and export, together with the estimated time of each detected event. Two annotators contributed the manual phenotype labels used as training data. The viral entry, replication and export training sets contained 859, 770 and 191 annotated cells, respectively. The time series of measurements for a tracked cell is referred to below as its trajectory. See Fig. 1C-F and Fig. S2A-E.

Event occurrence and timing were annotated separately. Random-forest classifiers [7] assigned viral entry, replication and export from summary features describing each trajectory. Errors in the less frequent class received greater weight during classifier training. See Fig. 1E, F and Fig. S2A-E.

Different features were used for each phenotype. Viral entry used nuclear spot number and consecutive spot detections. Replication used temporal changes in spot count, Fourier-derived fluctuation frequency, temporal autocorrelation and the transition from individually resolvable spots to a diffuse nuclear signal. Export used nuclear fluorescence intensity and its change over time, normalized to the mean intensity of the first three acquisitions (0-30 min). The individual features and their calculation windows are listed in Supplementary Table 2. See Fig. 1D-F and Fig. S2A-E.

The three calls are nested: a replication call required a positive viral entry call, and an export call required both viral entry and replication. Viral-entry time was assigned as the first acquisition with at least two detected nuclear spots, falling back to the first acquisition with at least one spot. Replication and export timing were estimated by separate random-forest regressors. Event times were reported as minutes after inoculation based on the 15-min imaging interval, with the first acquisition at 0 min.

#### Classifier evaluation and replication rescue

The automated calls of viral entry, replication and nuclear export were assessed by stratified five-fold cross-validation. Each trajectory remained entirely within one fold; models were trained on four-fifths of the annotated cells and evaluated on the held-out fifth. Timing models were evaluated by five-fold cross-validation among annotated positive cells. See Fig. 1E, F and Fig. S2D, E. This cross-validation evaluated discrimination among held-out annotated cells from the acquired screen; it did not assess transfer to new wells, plates or experiments. For Fig. 1F, the uncertainty-adjusted R2 was treated as a sensitivity metric. Each absolute prediction residual was reduced, with a floor at zero, by the mean absolute difference between event-time assignments made by two independent expert annotators: 0.25, 2 and 1.5 time points for viral entry, replication and export, respectively. Pearson r and the mean absolute error were calculated from the unadjusted annotations and predictions.

Because the same annotated cells were also used for feature selection, these results describe internal cross-validation and do not independently validate the feature-selection procedure.

One group of cells was systematically missed by the replication classifier: cells with few spots early in the trajectory, for which the change in VISUN signal during replication was small. These cells were recovered by an additional rule-based step. Cells were grouped by their early spot count, and the subsequent decline in the number of individually resolved spots was evaluated within each group. This decline accompanies the transition to a stronger, more diffuse nuclear VISUN signal in which individual spots can no longer be separated reliably. For the lowest-count group, the change in normalized nuclear VISUN intensity and similarity to the average trajectory of replication-positive cells provided two additional criteria. These rules were developed and assessed on the same cells and were not independently validated. See Fig. S2B, D. The replication ROC curve evaluates the base classifier, not this subsequent rescue step. Thresholded phenotype assignments were treated as fixed outcomes in downstream analyses; uncertainty in classification, event timing and rescue was not propagated into the phenotype tests.

#### Precision of phenotype fractions

Binomial sampling uncertainty was summarized as the half-width of a two-sided 95% Wilson score interval [8] for assumed phenotype fractions of 0.10, 0.25, 0.40 and 0.65 across sample sizes from 1 to 2,000 cells. For each phenotype, the reference sample size was twice the mean number of eligible cells per siControl experimental replicate because each perturbation was measured in two experimental replicates. The intervals assume independent binary observations and do not include classification error, correlations between cells or variation between experimental replicates. See Fig. S2F.

#### Observed and expected phenotype efficiencies

To compare phenotype efficiencies on a common scale, the effect size of each perturbation was expressed as log2(observed/expected), using all eligible cells from the retained experimental replicates. The phenotypes are nested: viral entry efficiency was calculated among all cells meeting the viral entry tracking requirements, replication efficiency among cells with detected viral entry, and export efficiency among replicating cells. See Fig. 2F, Fig. 3G, H and Fig. 4A-C.

For a perturbation with k positive cells among n eligible cells, the observed probability was calculated as (k + 0.5)/(n + 1). If p_i denotes the expected probability for eligible cell i, the expected probability was calculated as (sum_i p_i + 0.5)/(n + 1). The same 0.5 pseudocount was therefore applied to the observed and expected counts and prevented undefined logarithmic ratios.

The pooled perturbation effect size was the log2 ratio of these observed and expected probabilities. Replicate-specific effect sizes were calculated with the same equations using only the eligible cells from that experimental replicate. These effect sizes summarize the magnitude of a phenotype change; statistical support was assessed separately using the hierarchical model described below.

#### Agreement between experimental replicates

To assess whether correction made perturbation effect sizes more consistent between experimental replicates, replicate-specific effect sizes were compared for non-control perturbations with at least one eligible cell in each of two experimental replicates. Formal hit-testing eligibility was not required for this descriptive comparison. Perturbations lacking an estimate of the effect size in either replicate and repeated control conditions were excluded. See Fig. S3G, Fig. S4F and Fig. S5A.

Agreement was summarized by the Pearson correlation between replicate effect sizes and by the mean absolute difference between the two replicate effect sizes. The percentage of perturbations with improved agreement was calculated as the fraction for which the absolute replicate difference was smaller after correction than before correction. These comparisons were descriptive and were not used for hit calling.

### Cell eligibility and measurement for viral entry efficiency

To ensure that viral entry had sufficient time to be detected, cells were eligible for the final viral-entry correction when their track began at 0 min and continued through at least 285 min. A common cohort with complete early measurements from 0 through 90 min was used to avoid changes in cell composition caused by missing feature values. See Fig. 2B-F and Fig. S3A-I.

To obtain a less noisy estimate of cell state, properties that varied over time were averaged over one continuous window beginning at 0 min. For a cell with detected viral entry, the window ended at the first detected viral entry acquisition and was capped at 105 min, thereby restricting the measurements to the early part of the experiment. The detection acquisition itself was included so that cells first detected as positive at 0 min could also be retained. For a cell without detected viral entry, the endpoint was sampled from the distribution of entry endpoints in the same replicate. This gave cells with and without detected viral entry comparable numbers of observations and therefore comparable measurement precision.

Endpoint distributions were used only when they could be estimated reliably. This required at least 30 cells with detected viral entry, a bootstrap 95% interval for the mean endpoint no wider than 15 min, and a 95th-percentile cumulative-distribution error no greater than 0.20. If these criteria were not met, only the measurement at 0 min was used for every cell in that replicate, avoiding the use of an unstable endpoint distribution. Five endpoint assignments were generated independently to assess uncertainty introduced by endpoint sampling. Features were averaged in their original units within each assigned window and transformed as log(1 + x) to reduce the influence of highly skewed values.

The final correction used 16 predictors, defined in Supplementary Table 3: nuclear area, perimeter, solidity and extent; nearest-neighbor distance; density estimated from up to ten neighboring cells; neighbor counts within 50, 100 and 200 pixels; relative local crowding; Gaussian-weighted density at scales of 20, 50 and 100 pixels; the fraction of neighboring cells within 100 pixels; the number of nuclei in the well; and nuclear occupancy. Nuclear occupancy was calculated as the summed area of the segmented nuclei divided by the fixed field area of 2574 x 2574 pixels. To obtain stable structural estimates that did not depend on the viral entry outcome of an individual cell, well cell count and occupancy were defined as the median across acquisitions from 0 through 105 min and did not vary among endpoint assignments. See Fig. 2A, B, D, E and Fig. S3A, C, I.

### Normalization of viral entry efficiency

Cells can differ in their probability of viral entry because of their measured state and local environment rather than the targeted perturbation. To account for these differences, an expected viral entry probability was estimated for every eligible cell. The observed viral entry efficiency in each experimental replicate was then compared with the mean probability expected for cells with the same measured properties. See Fig. 2C-F and Fig. S3B-I.

Two reference pools were defined before the final model was fitted. The reference pool contained 91 experimental replicates: 28 retained siControl and siNP replicates and 63 auxiliary perturbation replicates representing 47 genes. This pool was the only source used to estimate the viral entry baseline for each plate. See Fig. 2C and Fig. S3B-F.

To identify the 63 auxiliary perturbation replicates in the reference pool, we screened for compatibility with plate-matched siControl and siNP replicates in both measured cell state and uncorrected viral entry efficiency. Perturbation replicates required at least 10 eligible cells, and their condition required at least 31 eligible cells in total. Passing these criteria indicated compatibility with the measured controls rather than proving that a perturbation had no direct effect. Because uncorrected viral-entry compatibility contributed to membership, this reference-pool definition was a frozen, outcome-informed development choice.

State compatibility was assessed from five prespecified measurements: nuclear area, nuclear solidity, local crowding within 100 pixels, the number of nuclei at 0 min and nuclear occupancy at 0 min (Supplementary Table 3). Each measurement was centered on the median of the siControl and siNP replicates from the same plate; control replicates were centered in a leave-one-out manner. A previously identified siControl outlier on plate 7, condition 245, was excluded from centering and calibration. Because individual plates contained too few controls to estimate a five-dimensional covariance reliably, a shared covariance with 10% shrinkage was estimated from the pooled plate-centered control residuals. For each of the five endpoint assignments, 250 repeated fitting and calibration splits were used to compare the squared Mahalanobis distance of each perturbation replicate with a 95% split-conformal cutoff. A replicate passed when it was accepted in at least 90% of these evaluations.

Raw viral entry efficiencies were then compared with the equally weighted mean of siControl and siNP efficiencies from the same plate. Binary sampling uncertainty was propagated using 50,000 draws from Jeffreys beta posteriors for the candidate and control replicates. For each plate, the initial compatibility margin was the 90th percentile of the absolute leave-one-control-out differences among controls. These margins were multiplied by 1.35, the smallest common factor for which 90% of the controls had at least 90% posterior support for compatibility. A perturbation replicate passed when its posterior compatibility was at least 90%. As a safeguard, all replicates of a condition were excluded when any measured replicate had compatibility support below 40%. See Fig. S3B, D-F.

To train the relationship between cell state and viral entry in regions of feature space that lay outside the original reference pool, the reference pool was extended with 16 replicates from eight perturbations: PABPC4, ANGPTL4, CANX, MCM3AP, SLFN11, MDM2, ABCC1 and SERBP1. These replicates expanded the measured range available for fitting but were not used to determine plate baselines. The resulting extended reference pool contained 107 replicates. See Fig. S3D-F.

A shared logistic-regression model related the 16 standardized cell-state measurements listed under “Cell eligibility and measurement for viral entry efficiency” to the binary viral entry call. The model was fitted across all plates, without providing plate identity as a predictor. Each experimental replicate received the same total fitting weight so that replicates containing more cells did not dominate the model. An L2 penalty was used to stabilize the coefficients of correlated measurements, with an inverse regularization strength of C = 0.01. This model was selected because more flexible models did not show a reliable advantage in held-out comparisons. See Fig. 2C-F and Fig. S3C-I. The 16 predictors were fixed before final fitting and were not selected from the phenotype outcomes; outcomes were used to estimate the prespecified model coefficients.

After the shared relationship had been fitted, a constant adjustment to the predicted log-odds was estimated separately for each plate. This adjustment aligned the mean predicted probability with the observed viral entry fraction in the reference pool on that plate and therefore accounted for differences in the plate-level viral entry baseline. The adjustment was estimated with equal total weight for each reference-pool replicate. The 16 additional replicates in the extended reference pool could influence the shared coefficients but could not influence these plate-specific adjustments. See Fig. 2C, F and Fig. S3B, C, G-J.

A separate model was fitted for each of the five endpoint assignments described under “Cell eligibility and measurement for viral entry efficiency”, and the resulting predicted probabilities were averaged for each cell. The expected viral entry probability for an experimental replicate was the mean of these cell-level probabilities. Replicate-level effect sizes and condition-level summaries were calculated as described under “Observed and expected phenotype efficiencies”. See Fig. 2C-F and Fig. S3G-I.

The effect of extending the reference pool was assessed using three repeats of four blocked folds for three predefined sets: the 28 retained siControl and siNP replicates, the 91-replicate reference pool and the 107-replicate extended reference pool. Plate-specific adjustments were estimated only from the corresponding reference replicates in each training fold; the 16 extension replicates were never used to estimate these adjustments. Performance was assessed from the absolute viral-entry effect size in held-out controls, coverage of the measured feature range and variation in expected probabilities across refits. Pool membership was fixed before this analysis; the comparison therefore evaluates the fitted models internally rather than providing independent validation of how pool members were selected. Feature coverage was evaluated using the 15 measurements that varied among the summarized experimental replicates. The number of neighboring cells within 50 pixels was constant at this level and was omitted from the coverage calculation only. See Fig. S3D-F.

### Diagnostics of the viral-entry covariates

To describe uncorrected associations between measured cell state and viral entry, each experimental replicate was treated as one observation. Its raw viral entry efficiency was centered by subtracting the unweighted mean across all included experimental replicates; no plate normalization was applied, so variation between plates was retained. Nuclear area was averaged across cells at 0 min. The number of neighboring cells within 100 pixels was averaged across eligible cells using the measurements defined under “Cell eligibility and measurement for viral entry efficiency.” Associations were summarized using two-sided Pearson and Spearman correlations. See Fig. 2B.

To assess whether normalization reduced variation among known controls, viral-entry effect sizes were compared before and after correction for each siControl and siNP experimental replicate. Before correction, the reference was a common control probability: observed siControl and siNP efficiencies were averaged within each plate with equal weight per replicate, and the resulting plate means were averaged with equal weight across plates. After correction, effect sizes were calculated using the plate adjustment and cell-specific expected probabilities described under “Normalization of viral entry efficiency.” This comparison was descriptive and used fitted values; it was distinct from the blocked validation of the reference pools. See Fig. 2C.

To assess which aspects of measured cell state accounted for variation in viral entry beyond the plate baseline, the 16 measurements of nuclear morphology, local cellular context and structural density listed under “Cell eligibility and measurement for viral entry efficiency” were divided into four groups: nuclear size, nuclear shape, local crowding and density, and well cell count with nuclear occupancy. Each group was evaluated separately by fitting a logistic-regression model using only the measurements in that group. The shared relationship across plates, equal total fitting weight per experimental replicate, separate fitting for the five endpoint assignments, averaging of the resulting cell probabilities, and plate-specific adjustments were otherwise applied as described under “Normalization of viral entry efficiency”. See Fig. S3C.

The 29 siControl and siNP experimental replicates with eligible cell measurements were divided into four folds while balancing the folds within each plate. The prespecified siControl outlier on plate 7, condition 245, was included only when it served as a held-out evaluation replicate and was never used for relationship fitting or plate-specific adjustment. For each fold, the held-out control replicates were excluded both from fitting the relationship and from estimating the plate-specific adjustment. Two residuals were then calculated for each held-out replicate: its log2 deviation from the plate baseline alone and its log2 deviation from the probability predicted by the feature-group model. Explained variation beyond the plate baseline was calculated as 100 multiplied by one minus the ratio of the mean squared group residual to the mean squared baseline residual. Each replicate contributed equally to both mean squared values. Positive values therefore indicate that the feature group reduced variation among held-out controls, whereas negative values indicate that it increased this variation.

The direction associated with each feature group was summarized from the standardized logistic-regression coefficients, averaged across folds and endpoint assignments. Measurements were oriented so that increasing values represented larger nuclei, stronger local crowding or density, and greater well cell count or nuclear occupancy; nearest-neighbor distance was reversed because smaller distances indicate greater crowding. Uncertainty was estimated by 5,000 bootstrap samples in which plates, rather than individual replicates, were resampled. Because the feature groups contain correlated measurements, their explained percentages are not additive.

### Cell-state differences and changes after correction

Raw and corrected effect sizes were calculated as described under “Observed and expected phenotype efficiencies”. For the raw effect size, the expected count was obtained from the reference probability for the corresponding plate. For the corrected effect size, the expected count was the sum of the cell-specific probabilities from the phenotype model. The signed change introduced by correction was defined as the corrected minus the raw log2 effect size. Reduction in absolute effect size was defined as |raw effect size| - |corrected effect size|. See Fig. 2E and Fig. S3H, I.

For cell-state summaries, measurements were averaged across the five endpoint assignments described under “Cell eligibility and measurement for viral entry efficiency” and summarized by their median across eligible cells in each experimental replicate. Each measurement was compared with the auxiliary perturbation replicates from the same plate, drawn from the frozen set of 63 that formed the auxiliary part of the reference pool. Differences were expressed as robust z-scores, with scale estimated as 1.4826 times the median absolute deviation of these reference values; the standard deviation was used when this scale could not be estimated. These robust z-scores were descriptive and were not interpreted as independent or causal contributions to the correction. See Fig. 2E and Fig. S3I.

### Inference of cell-cycle state

Cell-cycle state was inferred from integrated nuclear Hoechst intensity. To reduce single-frame noise, intensity was averaged through the earlier of 105 min and the first detected viral entry time. Values were z-scored within each experimental replicate by subtracting the replicate mean and dividing by the replicate standard deviation. For replicates containing at least 50 cells, a two-component Gaussian mixture model was fitted to the standardized intensities. Cells were assigned to the lower- or higher-intensity component, corresponding to G1- or G2-like states, when the posterior probability was at least 0.66; all remaining cells were assigned an intermediate state. Replicates with fewer than 50 cells were left unassigned. In the deposited data and analysis code, G1-like, intermediate and G2-like states are encoded as 1.0, 1.5 and 2.0, respectively. See Fig. S4C.

### Normalization of replication efficiency

To account for differences in incoming vRNP load and cell state, we estimated the expected replication probability for a control cell with the same incoming vRNP load, inferred cell-cycle state and viral entry fraction in its experimental replicate. This allowed replication effect sizes to be compared after accounting for these measured sources of variation. See Fig. 3H, Fig. 4A and Fig. S4C-F.

The replication model included cells that were tracked for at least 585 min, showed viral entry by 105 min and had available load and cell-cycle measurements. Incoming load was defined as the maximum number of nuclear vRNP spots detected before 120 min. The viral entry fraction of each experimental replicate was calculated among all trajectories tracked for at least 585 min. Separate random-forest models [7] were fitted for each plate using siControl and untreated control cells. The predictors were incoming load, the three cell-cycle-state indicators described in “Inference of cell-cycle state”, and the replicate-level viral entry fraction. Each model contained 300 trees, with a maximum depth of eight and at least 20 cells per terminal node. Models were fitted only when at least 200 training cells and both replication outcomes were available. Expected probabilities were predicted for all eligible cells and averaged within each experimental replicate. Replication effect sizes were then calculated as described in “Observed and expected phenotype efficiencies”. See Fig. 3H, Fig. 4A and Fig. S4C-F.

### Replication as a function of incoming load

To describe how replication probability depends on incoming vRNP load without including newly synthesized vRNPs, cells were retained when they were tracked for at least 585 min and showed viral entry by 105 min. Incoming load was defined as the maximum nuclear vRNP spot count through 105 min but, when replication began earlier, no later than 30 min before the detected replication onset. The final relationship was calculated separately for siControl and untreated cells. See Fig. 3F and Fig. S4B.

Cells were grouped by their observed incoming vRNP count in one-vRNP increments. For each bin, the observed replication fraction was the number of replication-positive cells divided by the number of cells positive for viral entry. Replication-positive and total cell counts were separately smoothed across neighboring bins using a Gaussian kernel with a standard deviation of 1.5 vRNPs, and the continuous relationship was calculated as their ratio. The smoothed relationship was evaluated where the effective cell count was at least eight. Two-sided 95% Wilson intervals were calculated from the smoothed positive and total counts. Because smoothing combines cells from neighboring bins, these intervals provide an approximate description of uncertainty rather than exact binomial confidence intervals for individual bins.

### Replication model diagnostics

To test whether the fitted relation between the predictors and replication generalized to control replicates not used to estimate it, we used four folds. In each fold, one of the four siControl or untreated replicates on each plate was excluded from random-forest fitting, and the model was refitted to the remaining three control replicates. The plate baseline and its calibration offset were retained from all controls because they represent the biological reference for that plate rather than the relation being tested. This analysis therefore tests the fitted predictor-response relation, but not independent estimation of the plate baseline. For each held-out replicate, we compared the absolute log2 effect size obtained using the plate baseline alone with that obtained after correction. See Fig. S4D.

To determine which predictor groups the fitted models relied on, incoming load, cell-cycle state, and the replicate-level fraction of cells positive for viral entry were permuted separately among control cells on each plate. The three indicators representing cell-cycle state were permuted together. For each group, importance was measured as the increase in Brier score, defined as the mean squared difference between the predicted probability and observed outcome. Plate-level increases were weighted by the number of control cells and divided by their sum across the three groups. The resulting values describe relative model reliance and should not be interpreted as fractions of biological variance explained. See Fig. S4C.

### Normalization of export efficiency

Export was assessed only in cells positive for viral entry and replication, because nuclear export can be observed only after both upstream events. Eligible cells had a track span of at least 585 min, viral entry by 105 min, and at least 300 min of observation after replication onset. To support measurement of the preceding cell state, cells also required at least 30 min of observations before detected viral entry, except when entry occurred within the first 15 min. Cells were retained only when the entry, replication and export assignments and the incoming-load measurement were available. See Fig. 4B, C and Fig. S5A, B. Before export summaries and hit testing, one siNP replicate with a documented export-classifier issue and one high-MOI untreated replicate containing only one eligible cell were omitted consistently from all export analysis paths.

Expected export probabilities were estimated separately for each plate using logistic regression with L2 regularization. Models were trained on siControl and untreated cells and required at least 120 eligible training cells and both export outcomes. The five predictors were the three indicators of cell-cycle state described under “Inference of cell-cycle state”, the replicate-level fraction of track-eligible cells positive for viral entry, and the replication fraction among cells with viral entry by 105 min. Predictors were z-scored using the plate-matched training controls. To limit extrapolation, each of the two replicate-level fractions was restricted to its range in the training controls before prediction. This restriction was applied separately to each fraction and therefore did not ensure that every combination of the two fractions had occurred in the controls. See Fig. 4B and Fig. S5A, B.

Cell-level expected probabilities were averaged within each experimental replicate. To account for residual differences between plates, these means were multiplied by the pooled observed-to-expected export ratio of the siControl and untreated replicates on the same plate. Observed and expected export probabilities were converted to effect sizes as described under “Observed and expected phenotype efficiencies”.

### Hierarchical phenotype testing and hit calling

To estimate statistical support for perturbation effect sizes while accounting for both cell-level sampling uncertainty and variation between experimental replicates, we fitted a hierarchical logistic-normal model. Individual cells were treated as binary observations nested within experimental replicates, not as independent experimental replicates. Cells from the same replicate shared a common deviation, whose variation was estimated from independent control replicates. A larger number of cells therefore improved the precision of the phenotype fraction within a replicate but did not increase the number of independent experimental replicates. See Fig. 2F, Fig. 4A, B and Fig. S3H-J, Fig. S4E and Fig. S5B.

For cell i in experimental replicate r of perturbation g, the expected probability p_ir was obtained from the corresponding phenotype model. The probability of the observed binary phenotype Y_ir was modeled as:

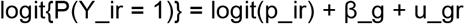

Here, β_g is the perturbation effect on the log-odds scale and u_gr is a replicate-specific deviation, with u_gr distributed as Normal(0, τ^2). The shared replicate deviation accounts for residual variation between experimental replicates and dependence among cells from the same replicate. The reported effect size remained the pooled log2(observed/expected) value defined above, rather than β_g.

Because most perturbations were measured in only two experimental replicates, τ was estimated from control replicates rather than separately for each perturbation. Expected probabilities for controls were obtained by cross-fitting so that an evaluated control replicate did not contribute to its own expected values. Control replicates were resampled with replacement 500 times, τ was fitted in each sample with β fixed at zero, and the 80th percentile of the resulting estimates was used. This conservative percentile reduced the risk of overstating evidence because of an unusually small estimate of between-replicate variation. τ was estimated separately for viral entry, replication and export.

For each perturbation, β_g was estimated by maximum likelihood while integrating over the replicate deviations using adaptive Gaussian-Hermite quadrature with 11 nodes. Statistical support was assessed by comparing the model with a freely estimated β_g against the null model β_g = 0 using a likelihood-ratio statistic. To calibrate this statistic without relying on its asymptotic chi-square distribution, null datasets were simulated from the fitted model with β_g fixed at zero while retaining the observed cell counts, expected probabilities and control-derived τ. At least 5,000 and at most 50,000 null datasets were generated sequentially, stopping after 100 simulated statistics equaled or exceeded the observed statistic. The empirical plus-one p-value, calculated as (exceedances + 1) / (simulations + 1), was used for multiple-testing correction and hit calling. Because this estimator is lower-bounded by 1 / (simulations + 1), it creates an artificial ceiling and ties after -log10 transformation. For volcano plots, p-values from the corresponding analytical chi-square test were adjusted separately and used only for vertical placement; they did not determine hit status. Analytical and empirical hit classifications were identical in the analyzed data.

Under the standard eligibility rule, an experimental replicate required at least 10 phenotype-eligible cells, and a perturbation required two retained replicates with more than 30 eligible cells in total. Fourteen viral entry perturbations were retained as documented technical exceptions: AHNAK, BST2, DNAAF5, IFI16, IFIT1, IFIT2, KCND3, KCNG1, LGALS3BP, MX1, MYH10, NCBP3, NCL and PCID2. In these cases, autofocus issues during image acquisition caused loss of the required early measurements, leaving the partner replicate without cells that satisfied the complete early-measurement cohort required for entry correction. The remaining replicate was tested with the same model and the same control-derived τ. These perturbations remained in the complete viral entry testing family but did not provide direct evidence of agreement between experimental replicates. See Fig. 2F and Fig. 4A-C.

BafA was omitted from hit testing because it was a pharmacological control rather than a gene perturbation.

The empirical p-values were adjusted separately for viral entry, replication and export using the Benjamini-Hochberg procedure [9]. Each testing family contained all perturbations to which the hierarchical test could be applied for that phenotype. A perturbation was called a hit when the adjusted empirical p-value was below 0.05 and the absolute pooled log2(observed/expected) effect size was at least 0.50, corresponding to an approximately 1.4-fold change. A single hit category was used. See Fig. 2F, Fig. 4A-C, Fig. S3H, J, Fig. S4E and Fig. S5B.

Raw and corrected results were calculated by fitting the same hierarchical framework separately to the two sets of expected probabilities. For the raw analysis, every eligible cell received the reference probability for its plate. For the corrected analysis, each cell received the probability from the phenotype model. τ, empirical p-values and Benjamini-Hochberg adjusted p-values were recalculated independently for the raw and corrected analyses, while the set of tested perturbations was kept the same. See Fig. S3H, Fig. S4E and Fig. S5B.

### Matched control comparisons

Repeated control conditions had up to 16 experimental replicates, whereas gene perturbations generally had two. To display controls with comparable support, control evidence was therefore based on matched two-replicate comparisons rather than on all available control replicates at once. See Fig. 2F, Fig. 4A, B and Fig. S3J.

The matched plate pairs were 1/4, 2/5, 3/6 and 7/8. Each comparison contained one eligible replicate from each plate in a pair, and all available combinations were evaluated with the hierarchical model described under “Hierarchical phenotype testing and hit calling”. The likelihood-ratio statistics from these matched comparisons were averaged for each control condition.

The support for this average statistic was calibrated by joint parametric-null simulation. Within each simulated dataset, every control replicate was generated once and reused in every matched comparison in which it occurred, preserving the dependence among comparisons that share a replicate. The empirical plus-one probability was calculated from at least 5,000 and at most 50,000 simulations, stopping after 100 simulated statistics equaled or exceeded the observed average.

For display on the volcano plots, this calibrated control-support probability was appended individually to the analytical perturbation p-values for the corresponding phenotype and adjusted with the Benjamini-Hochberg procedure. Controls, including siNP, remained outside the perturbation testing family, could not alter perturbation hit calls and were not assigned a hit status. The individual matched-pair comparisons in Fig. S3J remain descriptive two-replicate comparisons.

### Cross-phenotype hit profiles

For each gene and phenotype, the result was recorded as a hit, tested non-hit or not testable. Hits met both the adjusted p-value and effect-size thresholds defined under “Hierarchical phenotype testing and hit calling”. Tested non-hits passed the phenotype-specific eligibility rules but did not meet both hit criteria, whereas not-testable entries failed those rules. The documented single-replicate viral entry exceptions were evaluated with the same hit criteria. A gene’s cross-phenotype profile was defined by the phenotypes in which it was called a hit. Only genes with at least one hit were included in the profile summary. Control conditions, including siNP, were excluded. See Fig. 4C.

### Kinetic class archetypes

Cells that completed viral entry, replication and export were grouped by the timing between these events into recurring kinetic patterns termed classes. See Fig. 5A-D and Fig. S6B-D.

Class analysis was restricted to tracks spanning at least 1,050 min, with all three events detected in their expected order and viral entry occurring by 105 min. To limit contamination by uncertain export assignments, retained cells required an export-classifier probability of at least 0.75. Expert review identified the fastest class from an initial seven-class analysis as being enriched for unreliable export-positive assignments; cells assigned to this class were excluded. See Fig. 5A-E and Fig. S6B-D. This exclusion was an expert-curated analysis choice. A sensitivity analysis retained cells from the excluded class when they met the same export-confidence threshold and refitted six classes to assess how strongly the assignments depended on this curation.

Clustering used three values per cell: viral entry onset, log2(1 + replication delay after entry) and log2(1 + export delay after replication). Total completion time was not included because it is derived from these intervals and would give overall speed additional weight. Each clustering variable was limited to its 1st-99th percentile range and robustly scaled by subtracting its median and dividing by its interquartile range. The retained cells from controls and perturbations were clustered together by k-means into six classes using 120 initializations and a fixed random seed [10,11]. The resulting clusters were matched one-to-one to the retained class identities by maximizing cell overlap, and class numbers were ordered by increasing mean completion time. See Fig. 5A, B.

To summarize class usage across all conditions, retained successful cells were counted separately for each of the six classes. Within each condition, the six counts were divided by the largest class count, so that its most frequently used class had a value of one and classes without cells had a value of zero. The total number of retained successful cells was reported separately to distinguish the relative class distribution from its underlying support. This descriptive summary had no minimum cell-count requirement and was not used for statistical testing. See Fig. 5D and Fig. S6B, C.

### Choice of the number of classes

To assess which clustering resolutions were supported, values of k = 2 to k = 10 were evaluated using replicate-balanced silhouette analysis and held-out reconstruction. See Fig. S6A. The reported six-class fit was cell weighted because it describes the distribution of successful single-cell trajectories. The diagnostics below were balanced by experimental replicate to assess whether timing structure generalized across replicates rather than being dominated by replicates containing many cells.

For the replicate-balanced silhouette analysis, five cells were sampled from every experimental replicate, with replacement only when fewer than five cells were available. K-means clustering and silhouette calculation were repeated for 80 such samples at each value of k, using 40 initializations per fit. This gave each experimental replicate equal representation when assessing within-class compactness and separation between classes.

Held-out reconstruction assessed whether additional classes captured timing patterns that generalized to unseen data. K-means models with k = 1 to 10 were fitted in 30 within-plate splits of the experimental replicates, with both halves used in turn for training and testing. A complementary analysis left out one plate at a time. Percentile limits and robust scaling were estimated from the training data only. Reconstruction error was the squared distance from each held-out cell to its nearest training centroid, averaged first within experimental replicates and then across replicates. The contribution of each additional class was expressed as the percentage reduction in reconstruction error relative to k - 1.

These diagnostics supported a range of approximately four to seven classes rather than a unique statistical optimum. Six classes were selected within this range because their centroids represented six distinguishable combinations of viral entry, replication and export timing that were also recognizable in individual trajectories.

### Class-shift similarity between perturbations

To compare how perturbations redistributed successful trajectories among the six classes, each gene was represented by a class-shift profile. See Fig. 5E and Fig. S6D.

Genes required at least 14 retained successful cells. Observed class usage was calculated as the fraction of these cells assigned to each class. Expected fractions were estimated from siControl and untreated cells on the same plates, weighted by the number of successful cells contributed by the gene on each plate. The pooled control composition was used if no plate-matched reference was available. The class-shift profile comprised the six observed fractions minus their corresponding expected fractions. Profiles with no change in any class were excluded. See Fig. 5E and Fig. S6D.

Similarity between profiles was measured by cosine similarity [12], which compares the direction of redistribution independently of its magnitude. Each profile was normalized to unit length by dividing all six class-shift values by the square root of their summed squared values. Pairwise cosine distances, defined as one minus cosine similarity, were then used for average-linkage hierarchical clustering with optimal leaf ordering, placing perturbations with similar class shifts next to one another.

### Class changes relative to siControl

The comparison described in Class-shift similarity between perturbations used siControl and untreated cells together as the reference. Here, class changes were recalculated relative to siControl alone. Genes required at least 14 retained successful cells. See Fig. 5E.

For the displayed class changes, expected fractions were calculated from siControl cells on the same plates and weighted by the number of successful gene cells contributed by each plate. Profile displacement was defined as half the sum of the absolute differences between observed and expected class fractions. The 25 genes with the largest displacement were retained. Changes in individual classes were expressed as log2(observed/expected) without pseudocounts. Genes were ordered by average-linkage hierarchical clustering of their signed class-fraction shifts using cosine distance and optimal leaf ordering.

### Kinetic hit scoring

To identify perturbations that altered infection dynamics without first assigning cells to discrete classes, we compared their continuous single-cell timing distributions with the pooled siControl distribution. Cells required viral entry, replication and export to be detected in the expected order and an export-classifier probability of at least 0.75. Cells assigned to the unreliable fastest class identified during expert review of the initial seven-class analysis were excluded. Unlike the analysis described under “Kinetic class archetypes”, no minimum track duration or event-time limit was applied. Cells from the experimental replicates of each perturbation were pooled, and perturbations required at least 14 eligible trajectories.

Each cell was represented by its detected entry time, log2(1 + replication delay after entry) and log2(1 + export delay after replication). These coordinates were corrected for measured covariates before testing. Entry timing was corrected with the frozen gradient-boosting model fitted to the local-context features of siControl and siNP cells. Replication and export delays were corrected with ridge-regression models of incoming vRNP load fitted to siControl cells. Each reference replicate contributed equal total weight, and plate-specific residual offsets were included. The selected covariates and model families were fixed before testing perturbations and are listed in Supplementary Table 3.

To place the three coordinates on comparable scales, each corrected value was centred on the median of the pooled siControl cells and divided by their interquartile range. Viral-entry timing was then assigned one-third the weight of replication and export timing, which were weighted equally. This reduced the influence of the shorter and more discretely sampled entry interval. The difference between a perturbation and siControl was measured by energy distance using the Manhattan distance between cells. This statistic detects differences in the location, spread or shape of the complete timing distribution and adds differences across the three infection stages rather than allowing a change in one stage to be diluted by averaging.

The null hypothesis was that the corrected trajectories observed for a perturbation were a random sample from the pooled siControl population. Control-only diagnostics showed that corrected siControl dynamics were not more similar within plates than across plates and that randomly paired control samples were compatible with pooling. siControl cells were therefore pooled across plates and experimental replicates. For each perturbation, 30,000 null samples containing the same number of cells were drawn with replacement from this pooled population, and the distance statistic was recalculated. The empirical p-value was calculated as (b + 1)/(B + 1), where B = 30,000 and b was the number of null distances at least as large as the observed distance.

Empirical p-values were adjusted across all eligible perturbations using the Benjamini-Hochberg procedure. Perturbations with an adjusted p-value below 0.05 were classified as kinetic hits; no additional distance threshold was imposed. Control conditions were excluded from the multiple-testing family. This test was independent of the class-profile analyses described under “Class-shift similarity between perturbations” and “Class changes relative to siControl”: class assignments were used to interpret altered dynamics but did not determine kinetic hit status.

---

**Figure S1.**
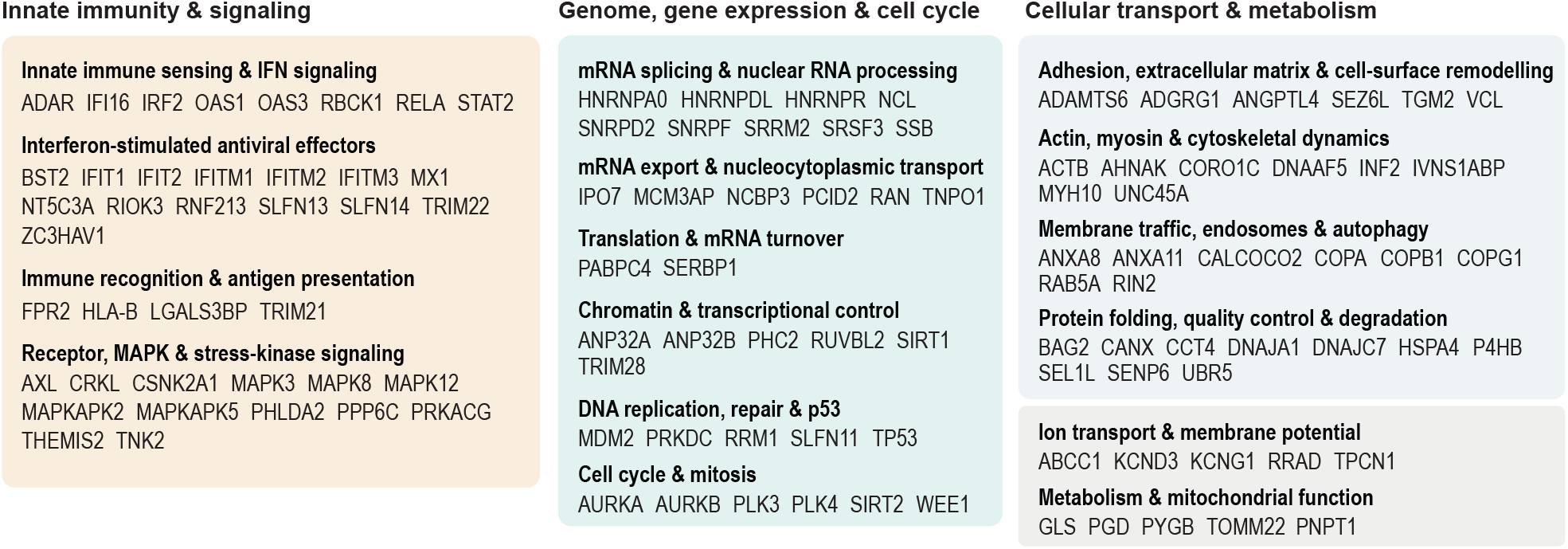
Composition of the siRNA library. The 115 targeted genes were assigned to functional modules within three broad themes: innate immunity and signaling, genome, gene expression and cell cycle, and cellular transport and metabolism. Assignments are curated to provide a general overview and do not include all canonical gene functions, as each gene was assigned to a single module.

**Figure S2.**
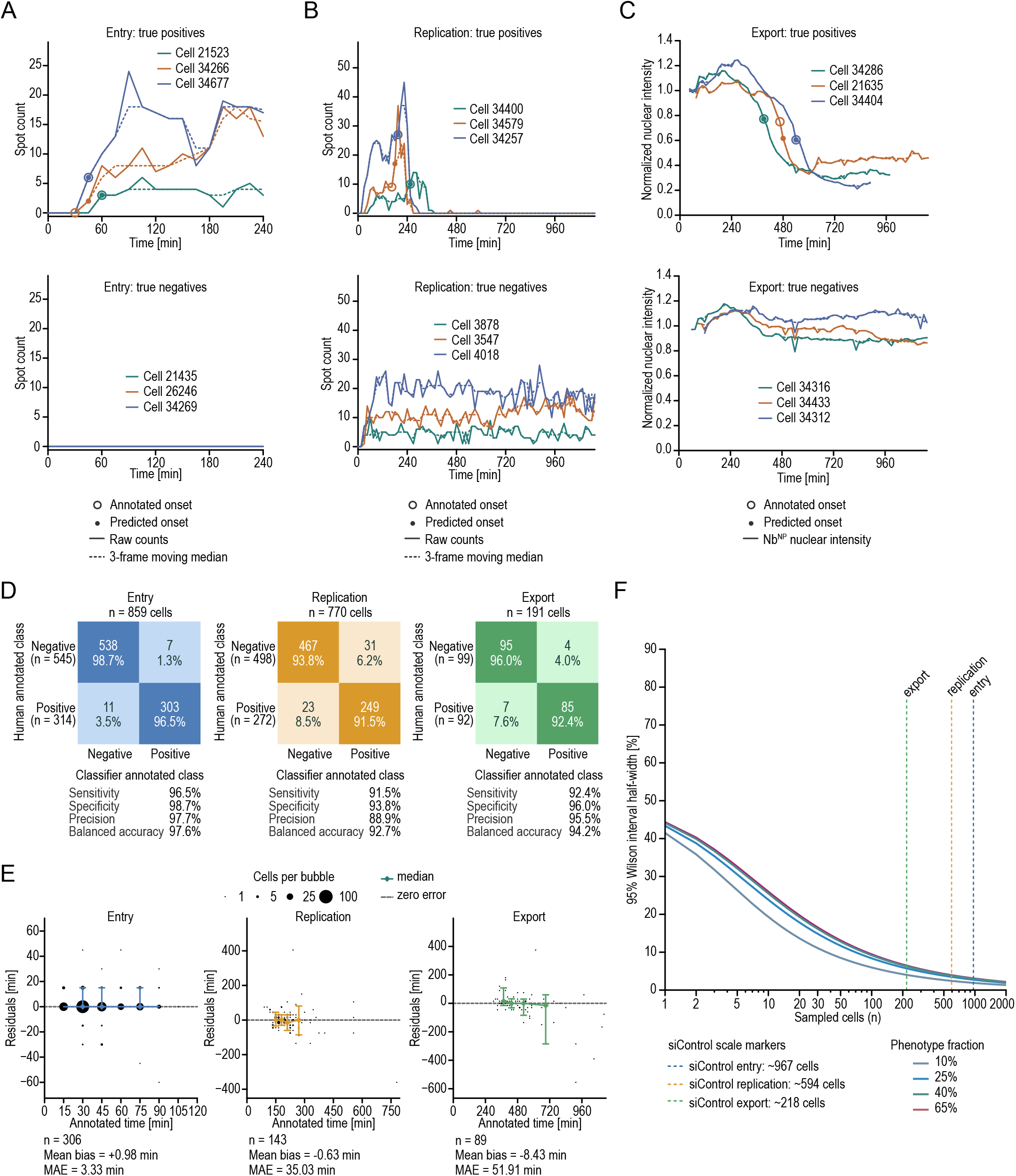
(A) Representative traces of VISUN spot count over time in single cells. Top: three cells manually annotated as positive for viral entry and correctly classified as positive. Bottom: three cells manually annotated as negative for viral entry and correctly classified as negative. Solid lines show raw VISUN spot counts per frame; dashed lines show moving median of three frames for spot counts. Open circles mark the manually annotated onset of viral entry, and filled circles mark the automatically estimated onset. (B) As in (A), but for the vRNA replication classifier. (C) As in (A), but for the vRNP nuclear export classifier, which operates on nuclear Nb^NP^ intensity rather than on spot counts (see Methods). Nuclear export is called from the sustained decline in nuclear Nb^NP^ signal that accompanies vRNP nuclear export. (D) Confusion matrices comparing the calls from each classifier with the manual annotations. The number of annotated cells is given above each matrix. Cell values give counts and the percentage of the corresponding manually annotated class (row). Sensitivity, specificity, precision and balanced accuracy are given below each matrix. (E) Timing residuals for viral entry (left), replication (middle) and nuclear export (right), calculated as follows: the onset time of viral entry, replication or nuclear export that was manually annotated was subtracted from the time that was automatically annotated, plotted against the annotated time given in minutes from inoculation at 0 min. Results show that the precision of automated calling is largely independent of the time from inoculation that the infection stage was called. Bubble area indicates the number of cells; colored points with whiskers give the median and 10th to 90th percentiles per time bin. The dashed line marks zero error. The number of cells, mean bias and mean absolute error (MAE) are given for each panel. (F) Precision of phenotype frequency estimates as a function of the number of cells sampled. Lines show the half-width of the 95% Wilson score interval for four phenotype frequencies. Narrower intervals indicate more precise estimates. Vertical dashed lines mark the approximate numbers of cells available across two siControl replicates for viral entry (∼967 cells), vRNA replication (∼594 cells) and vRNP nuclear export (∼218 cells).

**Figure S3.**
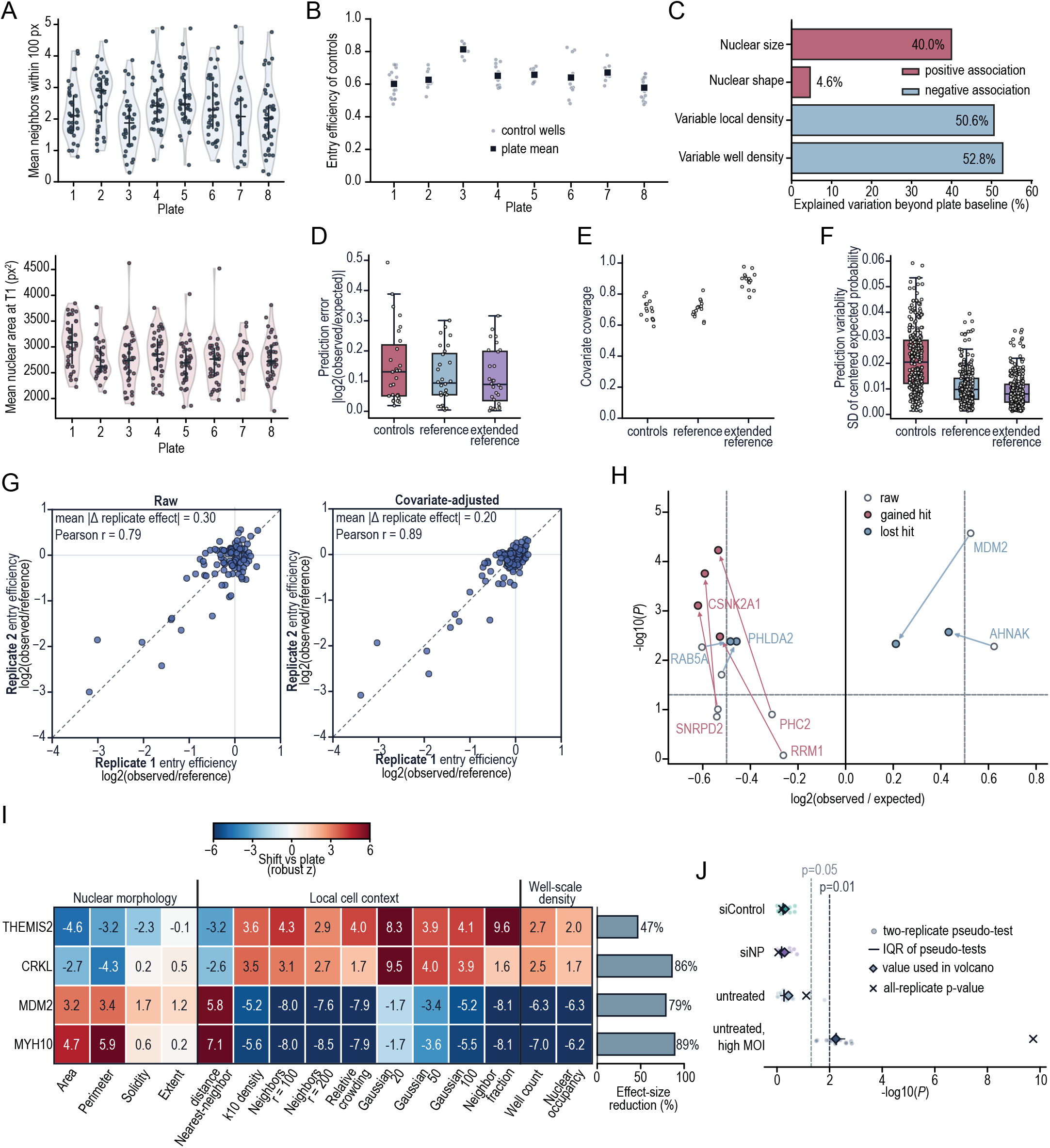
(A) Variation of cell density and cell morphology between plates and wells. (Top) Mean count of cells within a radius of 100 pixels varies between plates (x-axis) and between wells on each plate (dots). (Bottom) Mean nuclear size (expressed as nuclear area in square pixels) varies between plates and between wells on each plate. Vertical lines show the interquartile range, and horizontal lines mark the median. (B) Raw viral entry efficiency for the reference conditions used to estimate the mean on each of the eight screening plates. Grey points are individual reference wells, vertical bars show the interquartile range, and filled squares give the mean used for each plate. (C) Variation in viral entry efficiency explained by each feature group beyond the plate-specific mean. Each bar shows the reduction in prediction error for held-out siControl and siNP replicates relative to a model containing only the plate-specific mean. Red indicates an overall positive association with viral entry and blue an overall negative association. (D) Prediction error for viral entry models trained using only siControl and siNP wells (controls), the reference pool or the extended reference pool (see Methods). Each point represents one held-out reference well. Error is the absolute log2 ratio of the observed to the expected viral entry efficiency. Boxes show the median and interquartile range; whiskers extend to 1.5 times the interquartile range. (E) Coverage of the measured covariate space by the same three training pools. Each point represents one covariate and gives the fraction of its central screen-wide range covered by the corresponding pool. Higher values indicate broader coverage of the measurements encountered in the screen. (F) Variability in the predicted viral entry probability across repeated model fits for the same three training pools. Each point represents one experimental replicate. Lower values indicate that predictions were more stable when the model was refitted. Boxes show the median and interquartile range; whiskers extend to 1.5 times the interquartile range. (G) Agreement between the two experimental replicates for viral entry effects before (left) and after covariate correction (right). Each point represents one perturbation with at least one eligible cell in each of the two replicates. Raw effects are expressed as log2(observed/plate-specific mean), whereas corrected effects are expressed as log2(observed/expected) using the covariate model. The dashed line marks perfect replicate agreement. The mean absolute difference between replicate effects and Pearson r are indicated. Controls were omitted. (H) Changes in viral entry hit status after covariate adjustment. Open circles show raw estimates and colored circles the adjusted estimates; arrows connect values for the same gene. Only perturbations that gained or lost hit status are shown. Red indicates gained hits and blue lost hits. Vertical dashed lines mark the absolute effect-size cutoff of 0.50, and the horizontal dashed line marks the adjusted p-value cutoff of 0.05. (I) Full feature profiles for the four example wells shown in Fig. 2D-E. Values are plate-matched robust z-scores relative to the references. The color scale is clipped at ±6 for ease of display. Columns group nuclear morphology, local density and well density measurements. Positive and negative values indicate measurements above or below the plate-matched reference, respectively. Bars at right show the reduction in viral entry efficiencies after correction for each well. The feature deviations describe the measured cell states; they do not show how much each individual feature contributed to the correction. (J) BH-adjusted hierarchical p-values for the four controls, calculated from matched pairs of replicates. Dots show individual two-replicate comparisons. Black bars show the interquartile range. Diamonds show the mean -log10(BH-adjusted p-value) across these comparisons and are the values used in the volcano plot Fig 2F. Crosses mark the p-value if all replicates are used for calculation. The dashed lines mark the adjusted p-values of 0.05 and 0.01.

**Figure S4.**
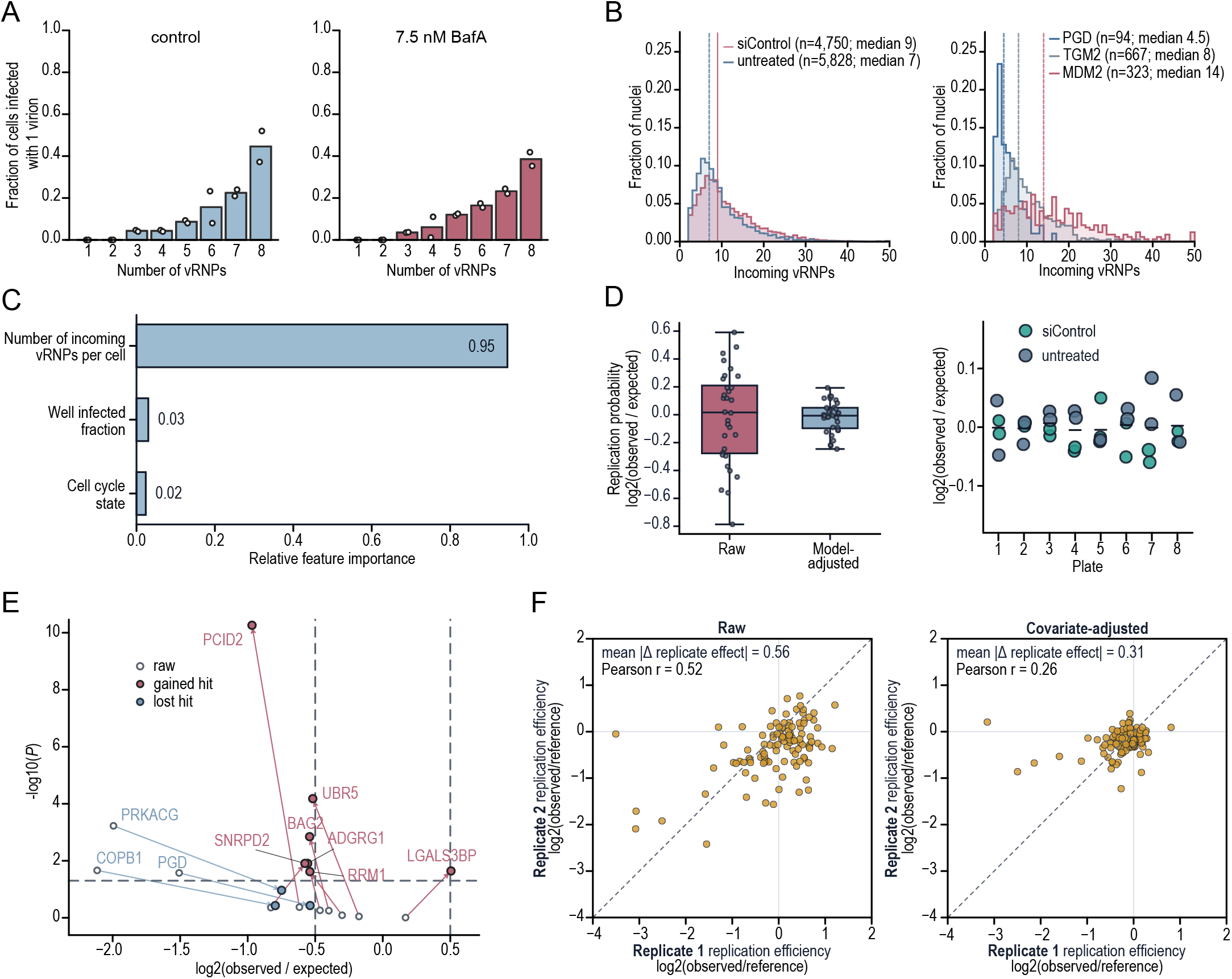
(A) Count of vRNPs in cells infected with one virion, shown for control cells (left) and cells treated with 7.5 nM BafA (right). Bars show the mean of two independent experiments, and circles show the individual experiments. The similar distribution in vRNP count in both conditions shows that BafA treatment reduces the number of incoming virions per cell without detectably altering the number of vRNPs delivered by each virion. (B) Count of incoming vRNPs before vRNA replication in screen experiments. Left: siControl and untreated cells. Right: three perturbations showing differences in the number of incoming vRNPs. Each histogram is normalized within the corresponding condition and shows the fraction of cells per one-vRNP bin; counts of 50 or more are included in the final bin. Dashed lines mark the median values; the legends give the median and the number of cells. (C) Relative importance of the features included in the vRNA replication model. For each feature group, importance was calculated as the increase in Brier score after its values were permuted, divided by the summed increases across all three groups. Estimates for each plate were weighted by the number of control cells. The number of incoming vRNPs in each cell contributes most strongly to the model; the well infected fraction and cell-cycle state contribute little. (D) Variation in vRNA replication efficiency among siControl and untreated cells before (Raw) and after (Model-adjusted) covariate correction. Left: points represent individual replicates; boxes show the median and interquartile range, and whiskers extend to 1.5 times the interquartile range. Right: corrected effects for siControl (green) and untreated cells (blue) on each plate. Corrected effects are expressed as log2(observed/expected). Because these controls were used to fit the model, this panel describes model fit rather than independent validation. The horizontal lines represent the mean of each plate. (E) Changes in vRNA replication hit status after covariate correction. Open circles show raw estimates and colored circles the corrected estimates; arrows connect values for the same perturbation. Only perturbations that gained or lost hit status are shown. Red indicates gained hits and blue lost hits. Vertical dashed lines mark the absolute effect-size cutoff of 0.50, and the horizontal dashed line marks the BH-adjusted p-value cutoff of 0.05. (F) Agreement between replicates for vRNA replication before (left) and after covariate correction (right). Each point represents one perturbation with at least one eligible cell in each of two replicates. Raw values are expressed as log2(observed/plate-specific siControl). Corrected effects are expressed as log2(observed/expected), with expected probabilities obtained from the model trained on siControl and untreated cells. The dashed line marks perfect replicate agreement. The mean absolute difference between replicate effects and Pearson r are indicated.

**Figure S5.**
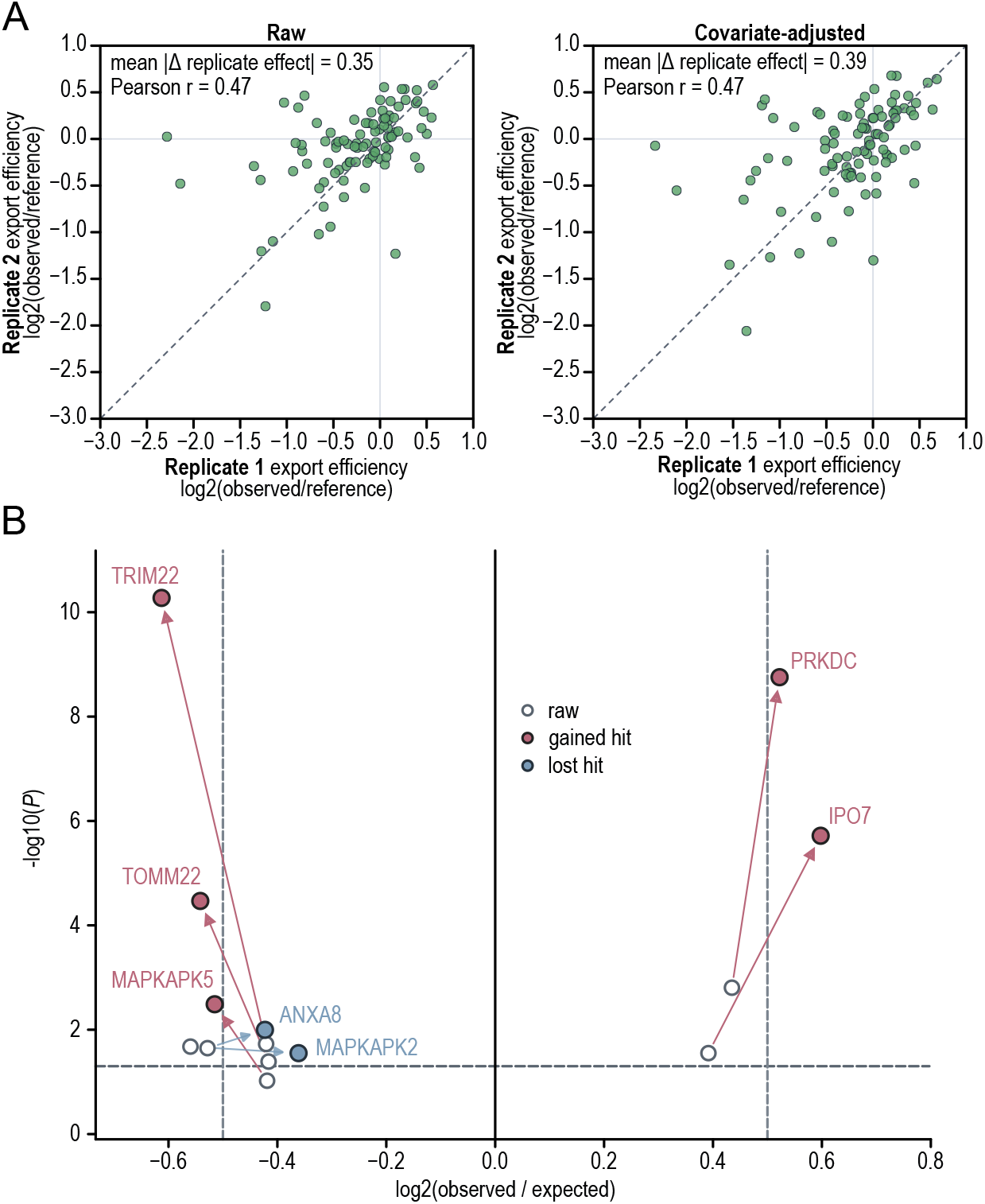
(A) Agreement between replicate effects for vRNP nuclear export using raw, baseline-corrected effects (left) and covariate-corrected effects (right). Each point represents one perturbation with at least one eligible cell in each of two replicates. Raw and corrected effects are expressed as log2(observed/expected). For raw effects, expected denotes the plate reference; after correction, it denotes the model-derived value. The dashed line marks perfect agreement. The mean absolute difference between replicate effects and Pearson r are indicated. (B) Changes in vRNP nuclear export hit status after covariate correction. Open circles show raw, baseline-corrected estimates and colored circles show the covariate-corrected estimates; arrows connect values for the same perturbation. Only perturbations that gained or lost hit status are shown, with labels placed at their corrected positions. Red indicates gained hits and blue indicates lost hits. Vertical dashed lines mark the absolute effect-size cutoff of 0.50, and the horizontal dashed line marks the BH-adjusted p-value cutoff of 0.05.

**Figure S6.**
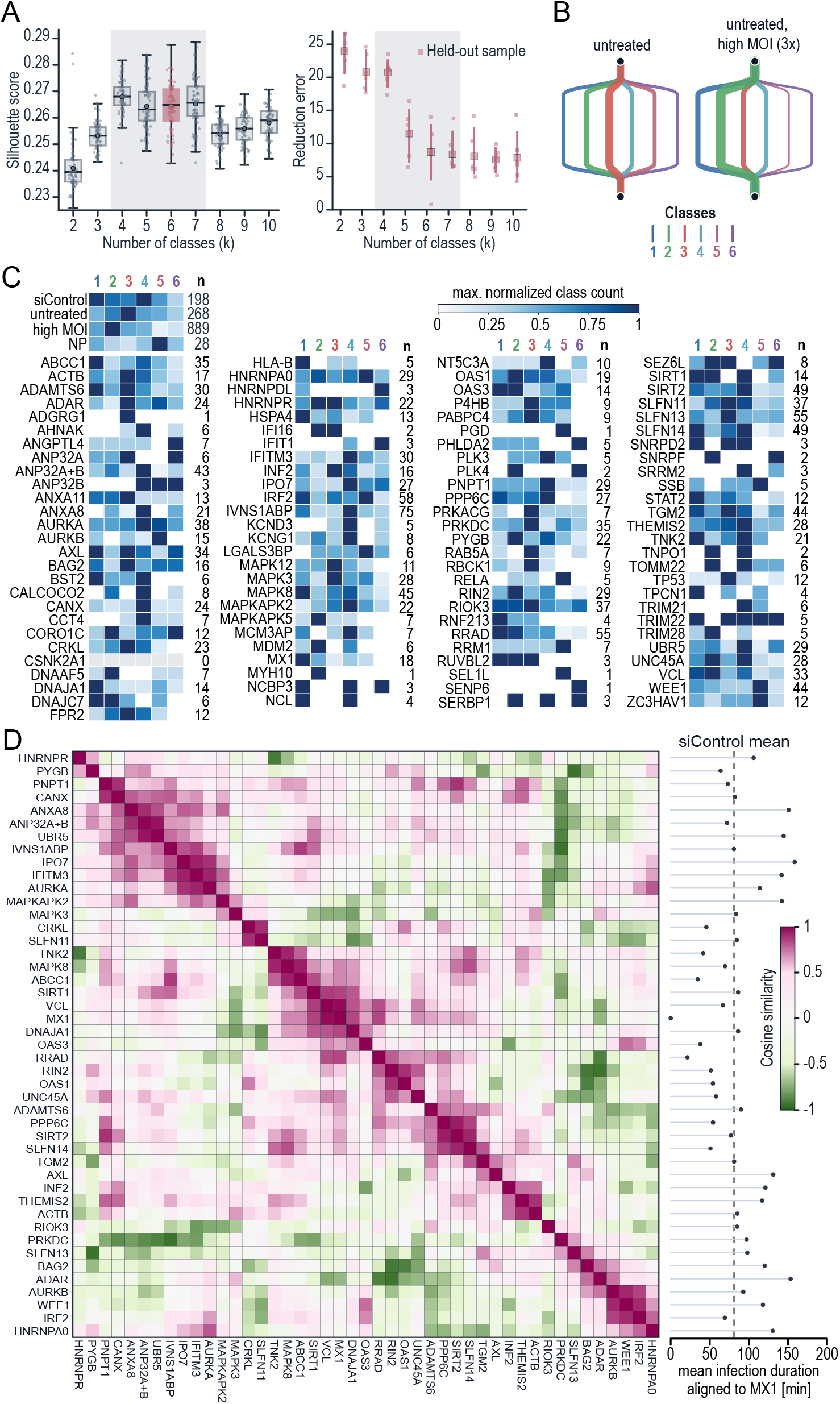
(A) Evaluation of clustering resolutions from k = 2 to k = 10. Left: silhouette scores after repeatedly drawing five cells from each experimental replicate, so that replicates with many cells did not dominate the comparison. Points show individual resamples, boxes show the median and interquartile range, and whiskers extend to 1.5 times the interquartile range. Right: improvement in the reconstruction of held-out replicates when one additional class was introduced; larger values indicate greater improvement. Small squares show individual comparisons, large squares the mean and vertical bars the 10th to 90th percentiles. Shading marks k = 4-7, the range considered for biological interpretation. (B) Class diagrams for untreated cells at standard MOI (left) and threefold higher MOI (right). Line width is proportional to the fraction of cells assigned to each class; colors and class numbers correspond to Fig. 5B. (C) Class distributions for all conditions. Each row represents one condition and each column one of the six classes. Color gives the number of cells assigned to each class, normalized to the most frequently used class within that condition; it therefore shows relative class usage within conditions rather than absolute cell numbers between conditions. The total number of cells included for each condition is given at right; white indicates that no cells were assigned to that class. (D) Pairwise cosine similarity between perturbations based on their changes in class usage. Perturbations with at least 14 cells included in the analysis are shown. Perturbations are ordered by hierarchical clustering of the cosine distances. Right: mean time from inoculation to vRNP nuclear export, aligned by subtracting the mean for MX1, the fastest perturbation. The dashed line marks the siControl mean.

**Supplementary Table 1: Gene master table**

Per-perturbation summary of the siRNA screen. The *Gene_master* sheet contains one row per perturbation covering identity and quality control, phenotype results for viral entry, replication and nuclear export, a probability summary, cell-state features, kinetic inference and the six-class kinetic profile. The *Controls* sheet summarizes the seven control conditions. The *Cosine_similarity* sheet gives the matrix of cosine similarities between class profiles shown in Fig. S6D. The *Data_dictionary* sheet defines all columns with data type, unit, description and source.

**Supplementary Table 2: Phenotype classification and timing models**

Specification of the models used to assign viral entry, replication and nuclear export and to estimate event timing. The *Model summary* sheet lists the six models — binary occurrence and event time for each phenotype — with method, annotated training set size and evaluation. The *Classifier_inputs sheet gives the trajectory summaries supplied to the three binary classifiers. The Timing*_*and_rescue* sheet lists the landmarks, timing inputs and post-classification rules applied after the base classifiers.

**Supplementary Table 3: Image-derived features and model covariates**

Definitions and use of all image-derived and cell-context measurements. The *Feature_definitions* sheet defines all features or feature families with channel or spatial scale, unit, aggregation window and analysis use; channel 1 is VISUN/vRNP and channel 2 is Hoechst/DNA. The *Model_covariates* sheet lists the predictors used in the viral entry, replication and export normalization models, with measurement window, preprocessing, model type and reference population.

## References

1. Johnson, N.P., and Mueller, J. (2002). Updating the accounts: global mortality of the 1918-1920 “Spanish” influenza pandemic. Bull Hist Med 76, 105–115. 10.1353/bhm.2002.0022.

2. Roberts, N.J., Jr., and Krilov, L.R. (2022). The Continued Threat of Influenza A Viruses. Viruses 14. 10.3390/v14050883.

3. Taubenberger, J.K., and Morens, D.M. (2006). 1918 Influenza: the mother of all pandemics. Emerg Infect Dis 12, 15–22. 10.3201/eid1201.050979.

4. Chou, Y.Y., Vafabakhsh, R., Doganay, S., Gao, Q., Ha, T., and Palese, P. (2012). One influenza virus particle packages eight unique viral RNAs as shown by FISH analysis. Proc Natl Acad Sci U S A 109, 9101–9106. 10.1073/pnas.1206069109.

5. Long, J.S., Mistry, B., Haslam, S.M., and Barclay, W.S. (2019). Host and viral determinants of influenza A virus species specificity. Nat Rev Microbiol 17, 67–81. 10.1038/s41579-018-0115-z.

6. Su, G., Chen, Y., Li, X., and Shao, J.W. (2024). Virus versus host: influenza A virus circumvents the immune responses. Front Microbiol 15, 1394510. 10.3389/fmicb.2024.1394510.

7. Haas, K.M., McGregor, M.J., Bouhaddou, M., Polacco, B.J., Kim, E.Y., Nguyen, T.T., Newton, B.W., Urbanowski, M., Kim, H., Williams, M.A.P., et al. (2023). Proteomic and genetic analyses of influenza A viruses identify pan-viral host targets. Nat Commun 14, 6030. 10.1038/s41467-023-41442-z.

8. Mayer, D., Molawi, K., Martinez-Sobrido, L., Ghanem, A., Thomas, S., Baginsky, S., Grossmann, J., Garcia-Sastre, A., and Schwemmle, M. (2007). Identification of cellular interaction partners of the influenza virus ribonucleoprotein complex and polymerase complex using proteomic-based approaches. J Proteome Res 6, 672–682. 10.1021/pr060432u.

9. Dupont, M., Krischuns, T., Gianetto, Q.G., Paisant, S., Bonazza, S., Brault, J.B., Douche, T., Arragain, B., Florez-Prada, A., Perez-Perri, J.I., et al. (2024). The RBPome of influenza A virus NP-mRNA reveals a role for TDP-43 in viral replication. Nucleic Acids Res 52, 7188–7210. 10.1093/nar/gkae291.

10. York, A., Hutchinson, E.C., and Fodor, E. (2014). Interactome analysis of the influenza A virus transcription/replication machinery identifies protein phosphatase 6 as a cellular factor required for efficient virus replication. J Virol 88, 13284–13299. 10.1128/JVI.01813-14.

11. Maes, A., Botzki, A., Mathys, J., Impens, F., and Saelens, X. (2024). Systematic review and meta-analysis of genome-wide pooled CRISPR screens to identify host factors involved in influenza A virus infection. J Virol 98, e0185723. 10.1128/jvi.01857-23.

12. Tripathi, S., Pohl, M.O., Zhou, Y., Rodriguez-Frandsen, A., Wang, G., Stein, D.A., Moulton, H.M., DeJesus, P., Che, J., Mulder, L.C., et al. (2015). Meta- and Orthogonal Integration of Influenza “OMICs” Data Defines a Role for UBR4 in Virus Budding. Cell Host Microbe 18, 723–735. 10.1016/j.chom.2015.11.002.

13. Heaton, B.E., Kennedy, E.M., Dumm, R.E., Harding, A.T., Sacco, M.T., Sachs, D., and Heaton, N.S. (2017). A CRISPR Activation Screen Identifies a Pan-avian Influenza Virus Inhibitory Host Factor. Cell Rep 20, 1503–1512. 10.1016/j.celrep.2017.07.060.

14. Stertz, S., and Shaw, M.L. (2011). Uncovering the global host cell requirements for influenza virus replication via RNAi screening. Microbes Infect 13, 516–525. 10.1016/j.micinf.2011.01.012.

15. Konig, R., Stertz, S., Zhou, Y., Inoue, A., Hoffmann, H.H., Bhattacharyya, S., Alamares, J.G., Tscherne, D.M., Ortigoza, M.B., Liang, Y., et al. (2010). Human host factors required for influenza virus replication. Nature 463, 813–817. 10.1038/nature08699.

16. Snijder, B., Sacher, R., Rämö, P., Damm, E.-M., Liberali, P., and Pelkmans, L. (2009). Population context determines cell-to-cell variability in endocytosis and virus infection. Nature 461, 520–523. 10.1038/nature08282.

17. Knapp, B., Rebhan, I., Kumar, A., Matula, P., Kiani, N.A., Binder, M., Erfle, H., Rohr, K., Eils, R., Bartenschlager, R., and Kaderali, L. (2011). Normalizing for individual cell population context in the analysis of high-content cellular screens. BMC Bioinformatics 12, 485. 10.1186/1471-2105-12-485.

18. Snijder, B., Sacher, R., Ramo, P., Liberali, P., Mench, K., Wolfrum, N., Burleigh, L., Scott, C.C., Verheije, M.H., Mercer, J., et al. (2012). Single-cell analysis of population context advances RNAi screening at multiple levels. Mol Syst Biol 8, 579. 10.1038/msb.2012.9.

19. Rabouw, H.H., Schokolowski, J., Muller, M., Baars, M.J.D., Dost, A.F.M., Bestebroer, T.M., Puschel, J., Clevers, H., Fouchier, R.A.M., and Tanenbaum, M.E. (2026). Live-cell single-vRNP imaging identifies viral gene expression signatures that shape influenza infection heterogeneity. Cell Syst 17, 101489. 10.1016/j.cels.2025.101489.

20. Heldt, F.S., Kupke, S.Y., Dorl, S., Reichl, U., and Frensing, T. (2015). Single-cell analysis and stochastic modelling unveil large cell-to-cell variability in influenza A virus infection. Nat Commun 6, 8938. 10.1038/ncomms9938.

21. Brooke, C.B., Ince, W.L., Wrammert, J., Ahmed, R., Wilson, P.C., Bennink, J.R., and Yewdell, J.W. (2013). Most influenza a virions fail to express at least one essential viral protein. J Virol 87, 3155–3162. 10.1128/JVI.02284-12.

22. Jacobs, N.T., Onuoha, N.O., Antia, A., Steel, J., Antia, R., and Lowen, A.C. (2019). Incomplete influenza A virus genomes occur frequently but are readily complemented during localized viral spread. Nat Commun 10, 3526. 10.1038/s41467-019-11428-x.

23. Schmidt, F.I., Hanke, L., Morin, B., Brewer, R., Brusic, V., Whelan, S.P., and Ploegh, H.L. (2016). Phenotypic lentivirus screens to identify functional single domain antibodies. Nat Microbiol 1, 16080. 10.1038/nmicrobiol.2016.80.

24. Lambert, G.G., Depernet, H., Gotthard, G., Schultz, D.T., Navizet, I., Lambert, T., Adams, S.R., Torreblanca-Zanca, A., Chu, M., Bindels, D.S., et al. (2020). Aequorea’s secrets revealed: New fluorescent proteins with unique properties for bioimaging and biosensing. PLoS Biol 18, e3000936. 10.1371/journal.pbio.3000936.

25. Ochiai, H., Sakai, S., Hirabayashi, T., Shimizu, Y., and Terasawa, K. (1995). Inhibitory effect of bafilomycin A1, a specific inhibitor of vacuolar-type proton pump, on the growth of influenza A and B viruses in MDCK cells. Antiviral Res 27, 425–430. 10.1016/0166-3542(95)00040-s.

26. Pachitariu, M., Rariden, M., and Stringer, C. (2025). Cellpose-SAM: superhuman generalization for cellular segmentation. bioRxiv, 2025.2004.2028.651001. 10.1101/2025.04.28.651001.

27. Gallusser, B., and Weigert, M. (2024). Trackastra: Transformer-based cell tracking for live-cell microscopy. arXiv:2405.15700. 10.48550/arXiv.2405.15700.

28. Dominguez Mantes, A., Herrera, A., Khven, I., Schlaeppi, A., Kyriacou, E., Tsissios, G., Skoufa, E., Santangeli, L., Buglakova, E., Durmus, E.B., et al. (2025). Spotiflow: accurate and efficient spot detection for fluorescence microscopy with deep stereographic flow regression. Nat Methods 22, 1495–1504. 10.1038/s41592-025-02662-x.

29. Swanson, J.A., Lee, M., and Knapp, P.E. (1991). Cellular dimensions affecting the nucleocytoplasmic volume ratio. J Cell Biol 115, 941–948. 10.1083/jcb.115.4.941.

30. Sun, E., He, J., and Zhuang, X. (2013). Dissecting the role of COPI complexes in influenza virus infection. J Virol 87, 2673–2685. 10.1128/JVI.02277-12.

31. Miyake, Y., Keusch, J.J., Decamps, L., Ho-Xuan, H., Iketani, S., Gut, H., Kutay, U., Helenius, A., and Yamauchi, Y. (2019). Influenza virus uses transportin 1 for vRNP debundling during cell entry. Nat Microbiol 4, 578–586. 10.1038/s41564-018-0332-2.

32. Zhao, L., Li, Y., Zhao, Y., Liu, Q., Lu, Y., and Ping, J. (2022). SRSF3 facilitates replication of influenza A virus via binding and promoting the transport of viral mRNA. Vet Microbiol 266, 109343. 10.1016/j.vetmic.2022.109343.

33. Cao, L., She, Z., Zhao, Y., Cheng, C., Li, Y., Xu, T., Mao, H., Zhang, Y., Hui, X., Lin, X., et al. (2024). Inhibition of RAN attenuates influenza a virus replication and nucleoprotein nuclear export. Emerg Microbes Infect 13, 2387910. 10.1080/22221751.2024.2387910.

34. Patil, A., Anhlan, D., Ferrando, V., Mecate-Zambrano, A., Mellmann, A., Wixler, V., Boergeling, Y., and Ludwig, S. (2021). Phosphorylation of Influenza A Virus NS1 at Serine 205 Mediates Its Viral Polymerase-Enhancing Function. J Virol 95. 10.1128/JVI.02369-20.

35. Lukoszek, R., Inesta-Vaquera, F., Brett, N.J.M., Liang, S., Hepburn, L.A., Hughes, D.J., Pirillo, C., Roberts, E.W., and Cowling, V.H. (2024). CK2 phosphorylation of CMTR1 promotes RNA cap formation and influenza virus infection. Cell Rep 43, 114405. 10.1016/j.celrep.2024.114405.

36. Bhat, P., Aksenova, V., Gazzara, M., Rex, E.A., Aslam, S., Haddad, C., Gao, S., Esparza, M., Cagatay, T., Batten, K., et al. (2023). Influenza virus mRNAs encode determinants for nuclear export via the cellular TREX-2 complex. Nat Commun 14, 2304. 10.1038/s41467-023-37911-0.

37. Xu, G., Xia, Z., Deng, F., Liu, L., Wang, Q., Yu, Y., Wang, F., Zhu, C., Liu, W., Cheng, Z., et al. (2019). Inducible LGALS3BP/90K activates antiviral innate immune responses by targeting TRAF6 and TRAF3 complex. PLoS Pathog 15, e1008002. 10.1371/journal.ppat.1008002.

38. Chua, S., Cui, J., Engelberg, D., and Lim, L.H.K. (2022). A Review and Meta-Analysis of Influenza Interactome Studies. Front Microbiol 13, 869406. 10.3389/fmicb.2022.869406.

39. Dubois, J., Terrier, O., and Rosa-Calatrava, M. (2014). Influenza viruses and mRNA splicing: doing more with less. mBio 5, e00070–00014. 10.1128/mBio.00070-14.

40. Krey, K., Risso-Ballester, J., Hamad, S., Maidl, S., Bilekova, S., Emslander, Q., Verin, M., Mundigl, S., Cernat, A., Piras, A., et al. (2026). The ISG Atlas: a loss-of-function analysis characterizes antiviral properties of interferon stimulated genes. Nat Commun 17. 10.1038/s41467-026-72732-x.

41. Haller, O., Kochs, G., and Weber, F. (2007). Interferon, Mx, and viral countermeasures. Cytokine Growth Factor Rev 18, 425–433. 10.1016/j.cytogfr.2007.06.001.

42. Bruurs, L.J.M., Muller, M., Schipper, J.G., Rabouw, H.H., Boersma, S., van Kuppeveld, F.J.M., and Tanenbaum, M.E. (2023). Antiviral responses are shaped by heterogeneity in viral replication dynamics. Nat Microbiol 8, 2115–2129. 10.1038/s41564-023-01501-z.

43. Chen, J., Liu, Y., Wu, B., Nikolaitchik, O.A., Mohan, P.R., Chen, J., Pathak, V.K., and Hu, W.S. (2020). Visualizing the translation and packaging of HIV-1 full-length RNA. Proc Natl Acad Sci U S A 117, 6145–6155. 10.1073/pnas.1917590117.

44. Ratnayake, D., Galloux, M., Boersma, S., Noerenberg, M., Sizun, C., Sacristan, C., Sourimant, J., Lakerveld, A.J., Gelderloos, A.T., Apperloo, L., et al. (2026). Pre-assembly of biomolecular condensate seeds drives RSV replication. Nature 652, 189–200. 10.1038/s41586-025-10071-5.

45. Boersma, S., Rabouw, H.H., Bruurs, L.J.M., Pavlovic, T., van Vliet, A.L.W., Beumer, J., Clevers, H., van Kuppeveld, F.J.M., and Tanenbaum, M.E. (2020). Translation and Replication Dynamics of Single RNA Viruses. Cell 183, 1930–1945 e1923. 10.1016/j.cell.2020.10.019.

46. Bock, C., Datlinger, P., Chardon, F., Coelho, M.A., Dong, M.B., Lawson, K.A., Lu, T., Maroc, L., Norman, T.M., Song, B., et al. (2022). High-content CRISPR screening. Nat Rev Methods Primers 2. 10.1038/s43586-022-00098-7.

47. Feldman, D., Singh, A., Schmid-Burgk, J.L., Carlson, R.J., Mezger, A., Garrity, A.J., Zhang, F., and Blainey, P.C. (2019). Optical Pooled Screens in Human Cells. Cell 179, 787–799 e717. 10.1016/j.cell.2019.09.016.

1. Haas, K. M. et al. Proteomic and genetic analyses of influenza A viruses identify pan-viral host targets. Nature Communications 14, 6030 (2023). 10.1038/s41467-023-41442-z

2. Fukai, Y. T. m2stitch. Zenodo (2021). 10.5281/zenodo.5139596

3. Pachitariu, M., Rariden, M. & Stringer, C. Cellpose-SAM: superhuman generalization for cellular segmentation. *bioRxiv* 2025.04.28.651001 (2025). 10.1101/2025.04.28.651001

4. Gallusser, B. & Weigert, M. Trackastra: Transformer-based cell tracking for live-cell microscopy. European Conference on Computer Vision, 467–484 (2024). 10.1007/978-3-031-73116-7_27. Software: https://github.com/weigertlab/trackastra

5. Dominguez Mantes, A., et al. Spotiflow: accurate and efficient spot detection for fluorescence microscopy with deep stereographic flow regression. Nature Methods 22, 1495–1504 (2025). 10.1038/s41592-025-02662-x

6. Haralick, R. M., Shanmugam, K. & Dinstein, I. Textural features for image classification. IEEE Transactions on Systems, Man, and Cybernetics SMC-3, 610–621 (1973). 10.1109/TSMC.1973.4309314

7. Breiman, L. Random forests. Machine Learning 45, 5–32 (2001). 10.1023/A:1010933404324

8. Wilson, E. B. Probable inference, the law of succession, and statistical inference. Journal of the American Statistical Association 22, 209–212 (1927). 10.1080/01621459.1927.10502953

9. Benjamini, Y. & Hochberg, Y. Controlling the false discovery rate: a practical and powerful approach to multiple testing. Journal of the Royal Statistical Society: Series B 57, 289–300 (1995). 10.1111/j.2517-6161.1995.tb02031.x

10. MacQueen, J. Some methods for classification and analysis of multivariate observations. Proceedings of the Fifth Berkeley Symposium on Mathematical Statistics and Probability, Volume 1, 281–297 (1967).

11. Lloyd, S. Least squares quantization in PCM. IEEE Transactions on Information Theory 28, 129–137 (1982). 10.1109/TIT.1982.1056489

12. Salton, G., Wong, A. & Yang, C. S. A vector space model for automatic indexing. Communications of the ACM 18, 613–620 (1975). 10.1145/361219.361220

